# Reproducible ALS- and FTD-Specific Transcriptomic Changes: A Brain snRNA-seq Meta-Analysis

**DOI:** 10.64898/2026.12.23.776318

**Authors:** Mai Yamakawa, Sahar Javadi, Minori Ohashi, Alex Meng, Kailee Ong, Malú Gámez Tansey, John Ravits, Jessica E. Rexach

**Affiliations:** University of California Los Angeles, David Geffen School of Medicine, Department of Neurology, Neurogenetics, Los Angeles, CA, 90095, USA; University of California San Diego School of Medicine, Department of Neurosciences, San Diego, CA, 92093, USA; Indiana University School of Medicine, Department of Neurology and Stark Neuroscience Research Institute, Indianapolis, IN 46202-2266, USA

**Keywords:** Amyotrophic lateral sclerosis, frontotemporal dementia, single nucleus RNA sequencing, rigor and reproducibility

## Abstract

Amyotrophic lateral sclerosis (ALS) and behavioral variant frontotemporal dementia (bvFTD) with TDP-43 protein pathology represent a neuropathological disease spectrum, comprised at each end by distinct clinical disorders that impact either motor or behavioral circuits. While clinically distinct disorders, ALS and bvFTD also show variable clinical, genetic, and neuropathological overlap, suggestive of both shared and distinct molecular mechanisms. Multiple comparative single-nucleus RNA-seq (snRNA-seq) studies of ALS and bvFTD have directly compared affected cerebral cortex tissues to confidently identify shared disease traits. Here, to confidently identify disorder-distinguishing transcriptomic traits of ALS and bvFTD, we combined high-dimensional Weighted Gene Co-expression Network Analysis (hdWGCNA) and predictive modeling across 3 publicly available 10X-based snRNA-seq datasets to define and score robust modules that predict ALS and bvFTD status within motor or frontal cortex respectively, regardless of sporadic or C9orf72 expansion-associated ALS and bvFTD. We found robust shared and distinct traits between C9orf72 hexanucleotide expansion carriers and sporadic cases, indicating close molecular phenotypic alignment. ALS neurons specifically showed coordinated up-regulation of antisense lncRNAs located within exceptionally long synaptic genes, which were reproducibly downregulated in bvFTD frontal cortex. bvFTD cases displayed multiple distinct glial states, including oligodendrocytes engaging in increased stress signaling and reduced maturation/myelination states and decreased lncRNAs in astrocytes. The transcriptional changes in human iPSC-derived neuron models with TDP-43 dysfunction recapitulated bvFTD transcriptomic changes only partially and not at all for ALS. This study demonstrates that while ALS and bvFTD with TDP-43 pathology share considerable cellular molecular overlap, they also involve reproducible, distinct, and specific molecular changes of neurons and glia in the cerebral cortex.

## Introduction

Amyotrophic lateral sclerosis (ALS) and behavioral variant frontotemporal dementia (bvFTD) are fatal and incurable neurodegenerative disorders. ALS involves upper and lower motor neuron death, causing muscle weakness in the limbs and in muscles used for breathing and swallowing. bvFTD involves neuronal death and gliosis of the social brain, causing deterioration of social and executive function. Therapeutic development for ALS and bvFTD is hindered by the lack of precise knowledge in pathogenesis, especially pertaining to sporadic disease, making an in-depth understanding of molecular changes in the postmortem disease brains vital to advance the field of ALS/FTD.

A main pathological hallmark of ALS is the loss of nuclear DNA/RNA-binding protein TDP-43 (encoded by *TARDBP*) and its mislocalization to the cytosol, with or without cytosolic inclusion bodies, observed in neurons and oligodendrocytes, and less so in astrocytes of postmortem central nervous system (CNS) tissues.^1,2^ TDP-43 pathology is also found in half of cases of bvFTD.^3^ Moreover, ALS and bvFTD with TDP-43 (FTLD-TDP) can occur concurrently in the same patient, such that clinically apparent symptoms of one disorder can be measured in up to 10 % of cases with the other disorder.^4^

Recent efforts have applied cellular and molecular profiling to ALS tissues, including comparisons with FTLD-TDP to identify shared and distinct phenotypes and sampling regions with variable TDP-43 pathology and neuronal loss. Moreover, recent advances in single-nucleus transcriptomics have enabled understanding molecular changes at the single-cell level using high-throughput next-generation sequencing, identifying differentially vulnerable cell types, regulatory drivers of disease states, and mapping cell-specific quantitative traits of genetic variants.^5–7^

Despite their advantages, single-nucleus RNA-seq (snRNA-seq) studies also present technical challenges compared to other high-throughput sequencing methods. A major challenge is the lack of efficient analytical methods that generate sufficiently batch-corrected, integrated expression count matrices to fully integrate results across libraries from distinct studies beyond cell identity and marker alignment.^8^ Moreover, while disease traits can be readily observed within each study, identifying disorder-distinguishing traits reproducibly across studies requires greater statistical stringency. Analytical methods are vital for extracting robust, reproducible findings from multiple smaller studies to improve reproducibility reporting in single-cell RNA-seq studies.

Here, we used logistic regression to identify reproducible, cell type-specific disease-associated changes across multiple snRNA-seq datasets of postmortem brains with ALS/FTLD-TDP (FTD hereafter).^9–11^ Specifically, we used the largest existing ALS/FTD brain snRNA-seq dataset, including both ALS/FTD caused by the hexanucleotide repeat expansion in C9orf72^12,13^ (C9-ALS/FTD) and sporadic ALS/FTD cases^9^ to define modules using high-dimensional Weighted Gene Co-expression Network Analysis (hdWGCNA)^14^ and then projected them into two independent smaller datasets of C9-ALS/FTD cases^10,11^ to test reproducibility. We ranked projected modules based on accuracy in predicting disorder status of the sample in an independent second dataset using logistic regression. We further tested whether these findings are present in model systems for TDP-43 and FUS dysfunction and in the transcriptome of lower motor neurons in the spinal cord from ALS patients. This approach identified several cell type-specific, disease-associated gene expression network modules that are robust across the three ALS/FTD datasets. Given ongoing challenges in snRNA-seq data harmonization, we also report factors, roadblocks, and solutions that drive data divergence across snRNA-seq studies as an added technical and methodological resource.

## Materials and methods

### snRNA-seq sequencing datasets used in this manuscript and preprocessing

We combined three datasets, which we refer to by the first author in their corresponding manuscript: Pineda,^9^ Li^10^, and Gittings.^11^ The sample demographics, sample size, and snRNA-seq sequencing (snRNA-seq) library characteristics (CellRanger QC metrics) for each study, as the median across samples in the study, are presented in **Table 1**. Notable differences include that the Pineda and Li datasets are both derived from samples from the Mayo Clinic Brain Bank, whereas the Gittings dataset is generated from samples from the Target ALS Human Postmortem Tissue Core, the Queen Square Brain Bank for Neurological Disorders, and the Banner Sun Health Research Institute Brain and Body Donation Program. All three snRNA-seq datasets were generated with 10X 3’ v3 chemistry and sequenced on the Illumina NovaSeq 6000 platform. While information on the sequencing process is limited, the authors of the Pineda and Li datasets sequenced each sample (tissue from one subject), whereas in the Gittings dataset, samples were split into multiple sequencing runs and the reads were later concatenated for processing. Postmortem interval (PMI) is an important sample-level covariate related to sample quality that can be associated with changes in sequencing data quality;^15^ however, Pineda and Li datasets have some cases with missing PMI, warranting multiple imputation (**Supplementary Fig. 1**).^16,17^ Missing PMI was imputed using R mice packages v3.17.0^18^ “lasso.norm” method with diagnosis, age, and sex as covariates for the number of times along with the percentage of missing data (Pineda: 20 times, Li: 50 times) and averaged across all imputations.^19,20^ Imputed PMI was used in the downstream analyses.

**Table 1.** Demographics of samples in the three studies used in this article.

Meta-analysis was completed using the raw sequencing data from each study, which was curated and processed jointly for outlier removal, doublet removal, reference-based cell annotation, and quality filtering. Specifically, Raw FASTQ files for all studies included in the meta-analysis were downloaded for unified preprocessing (Pineda et al., 2024, downloaded on 2/19/2024; Li et al., 2023, downloaded on 2/12/2024; and Gittings et al., 2023, downloaded on 2/24/2024). All analyses were performed using Seurat v4.3.1^21^ on R v4.4.1. Raw FASTQ files were aligned and converted to a gene expression count matrix using CellRanger v9.0.1 to GRCh38.^22^ Library-level preprocessing and QC were performed uniformly: after loading the CellRanger output into Seurat, ambient RNA was removed using SoupX v1.6.2,^23^ and outlier nuclei were removed per library with the following criteria: number of genes per nucleus is outside of mean ± 3 standard deviations; percentages of mitochondrial genes ≥ 5 %; ribosomal genes ≥ 5%; and hemoglobin genes > 0.1%. All studies have comparable ranges for each QC metric per cell type after sample-level QC (**Supplementary Fig. 2-4**). Doublets were removed using Doublet Finder v2.0.3.^24^ After this library-level QC, libraries were merged into one Seurat object per study, and cell types were annotated using the Azimuth pipeline with the human motor cortex reference.^21,25^ Pineda and Li datasets were subclustered per major subclass, and clusters with close to 50% mixture of different cell identities were removed. This process was skipped for Gittings data as the clusters with ambiguous identity were not apparent. Clusters consisting of standalone samples were removed after empirical unsupervised clustering. To visualize the Jaccard index of genes ranked by expression in frontal cortex layer 2/3 IT neurons from control and C9FTD cases, for example, we calculated the percentage of cells expressing each gene, then ranked the genes by this number, and calculated the Jaccard index across libraries for each quartile.

### Differential gene expression analysis on layer 2/3 intratelencephalic (IT) excitatory neurons

An aggregated expression matrix per sample (pseudobulk) was generated for layer 2/3 IT neurons for C9FTD cases of the Pineda, Li, and Gittings datasets, and differential gene expression analysis was performed using limma-voom,^26^ with the model:

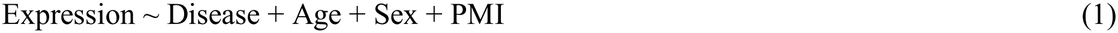

Statistically significant genes were extracted with a false-discovery rate (FDR) cutoff of < 0.05. Logistic regression was performed for whether a differentially expressed gene (DEG) in one dataset belongs to the intersection between the Pineda and Gittings datasets as follows:

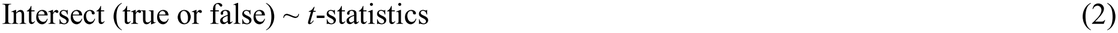

For upregulated and downregulated DEGs, respectively.

### hdWGCNA

Original WGCNA modules were defined using the Pineda dataset and the R hdWGCNA package v0.4.03, following the developers’ instructions,^14^ per cell type, per region, and separately for C9 cases and sporadic cases using shared control samples. To maximize module membership, we first applied this method to the Pineda dataset, which has more cases, including sporadic ALS/FTD cases, than the other two datasets (Li and Gittings). We separated C9 and sporadic cases, as we expected more homogeneous molecular changes in C9 cases than in sporadic cases without known genetic mutations. To remove region-specific effects, we analyzed motor and frontal cortex samples separately. A total of 14 cell types x 2 regions x 2 groups (C9 vs sporadic), minus L5ET neurons in the frontal cortex (not enough cells) = 54 runs of hdWGCNA. Metacell generation was limited within the same sample and with default parameters except: k=2 for rare deep layer excitatory neurons and others: k=10 (default k=50); max_shared=10 for rare deep layer excitatory neurons and inhibitory neurons (default 15); max_shared cells =10 for rare deep layer excitatory neurons and inhibitory neurons; target metacells =100 and 50 for rare deep layer excitatory neurons (default 250). Dynamic tree-cut parameters were selected visually to correspond to gene groups with high or low correlation coefficients with the trait (mms=20, ds=4, dthresh=0.07; except L2/3 IT, L5 ET, and Sst: mms=40). Module trait correlation analysis was performed on module eigengenes (ME) defined as the right-singular vectors after singular value decomposition using linear mixed-effects models using lme4 v1.1-36^27^, lmerTest v3.1-3^28^, and modelsummary v2.3.0 packages^29^ as below (UMI is the log of the total number of molecules detected within the cell):

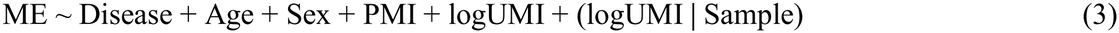

The covariates were selected using an ANOVA likelihood ratio test. Modules with a p-value for disease <0.1 after FDR correction across all modules generated by one run (per cell type, per region, per group (C9 vs sporadic)) were identified as significantly disease-associated modules. To categorize modules that are redundant across genotypes, regions, and cell types, hierarchical clustering using Gower distance on normalized and standardized kMEs for the top 20 hub genes in each module was performed. UMAP transformation was performed using complete cases with the network connectivity. Clustering performance was determined visually using module trait correlation per module.

### Module preservation analysis with logistic regression predictive modeling

Gene network modules defined by hdWGCNA were projected onto each other dataset by calculating the first right singular value decomposition of the normalized expression matrix, with gene module assignments as defined by the developers’ instructions.^14^ Module projection was performed to corresponding cell types and regions in the other two datasets (Li and Gittings) according to the hdWGCNA developer’s instructions.^14^ All modules derived from motor and frontal cortex in the Pineda dataset were projected to the Gittings frontal cortex datasets. Briefly, singular value decomposition is performed on the normalized and scaled count matrix in the second dataset for the genes that are members of the projected modules, and ME is calculated as the right-singular vectors. To test reproducibility of network modules that were significantly disease-associated in the largest dataset (Pineda), logistic regression predictive modeling was implemented. As summary statistics of ME per sample, the mean ME of the top 5-20 percentile cells per sample ranked by ME for upregulated modules, and the bottom 5-20 percentile cells per sample for downregulated modules were calculated. The percentile cutoffs of 5, 10, and 20 did not lead to any differences in predictive performance across different cutoffs. Pineda dataset was split into 80:20 for training and validation using caret v7.0-1,^30^ for logistic regression to predict disease status per case:

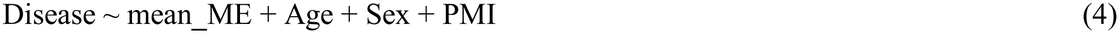

This was iterated 10 times, and the mean of the best thresholds was used for prediction in the second dataset using the pROC v1.18.5 package.^31^ This was performed for ALS and FTD separately, so that the dependent variable is binary. Module preservation was defined as concordant signs of disease coefficients in module trait correlation with predictive AUC > 0.6. For FTD, because of the abundance of preserved modules, we report only modules with AUC > 0.7 in the main text. We performed a similar procedure to identify modules that distinguish ALS from FTD, starting from the 150 significantly disease-associated modules. For this comparison, in addition to the two module-preservation criteria described above, we also included the preserved relationship of coefficients from module-trait relationship analysis between ALS and FTD.

### Enrichment analysis of RNA-binding proteins’ binding sites in preserved modules

RBP binding sites data were parsed from ENCORI and POSTAR3, limited to brain samples.^32,33^ ENCORI contained 4 RBP CLIPs (TDP-43^34^ - E-MTAB-527 and E-MTAB-530, FUS^35,36^ - GSE40653 and E-MTAB-3534, MBNL2^37^ - GSE68890, and nELAVL^38^ - GSE53699), and POSTAR3 had only one unique brain CLIP dataset for FUS^39^ (GSE43308). Using the GRCh38 GTF file (version 32 (Ensembl 98)) used in the CellRanger v9.0.1 pipeline, we created length-matched protein-coding transcripts as the control genes for each module. We did this for sense parent genes of ALS_up1 and antisense lncRNAs in ALS_up1. We calculated the observed difference in mean RBP binding density between each module and its matched controls and compared it with a null distribution generated by 10,000 within-pair label permutations. Empirical one-sided *p*-values were calculated as the proportion of permutations producing a mean paired difference at least as large as the observed difference, with a +1 correction to both numerator and denominator. Multiple testing correction was performed across 5 RBPs for each module using the Benjamini-Hochberg method.

### Correlation analysis between preserved neuronal modules from ALS/FTD brains and published transcriptomic data with TDP-43 and FUS perturbation

Raw FASTQ files of the following datasets were downloaded from NCBI GEO: TDP-43 knockdown (KD) in SH-SY5Y cells (GSE122069)^40^; TDP-43 KD in iPSC-derived motor neurons (GSE121569, GSE122069)^41,42^; TDP-43 KD in NGN2-induced iNeurons (GSE252892)^43^; endogenous tagging and induced TDP-43 cytosolic translocation in iPSC-derived motor neurons (GSE290436)^44^; TDP-43 sorted nuclei from FTLD-TDP brains (GSE126543)^45^; laser microscopy dissection of human spinal motor neurons (GSE76220, GSE115130, GSE76514, GSE93939)^46–48^ - duplicated samples were removed according to a previous meta-analysis article^49^; and FUS KD in iPSC-derived motor neurons as well as FUS R521G mutant lines (GSE77702).^50^ Adapter sequences were detected using fastp v1.1.0^51^ and trimmed using cutadapt v5.2,^52^ then mapped to the reference genome (GRCh38, Ensembl release 98), which is the same reference as the CellRanger pipeline for 10X 3’ v3 chemistry, to achieve a concordant namespace for noncoding RNAs, using HISAT2 v2.2.1.^53^ After sorting and indexing with Samtools v1.10,^54^ gene expression counts were derived using the featureCounts function of the Subread v2.1.1 package.^55^ Differential gene expression (DGE) analysis was performed using limma-voom.^26^ The Spearman correlation coefficient was calculated between network connectivity (kME) of observed neuronal preserved modules and *t*-statistics from DGE analysis. *p-*values are corrected for multiple testing using the Benjamini-Hochberg method across 11 datasets for each module.

### Alignment and junction read analysis for antisense lncRNAs in ALS_up1, ALS_oligo_up1, and FTD_astro_down1

For 5 representative samples in the Pineda dataset (210910_MCX_ALS_131_snRNA-C2, 210910_MCX_ALS_132_snRNA-C3, 210526_PN_301_snRNA-D7, 210526_PN_302_snRNA-D8, 210526_FTLD_235_snRNA-D1), transcript reads were parsed from BAM files in the CellRanger output and annotated as lncRNAs in the three modules. Supporting evidence for these lncRNAs is summarized in **Supplementary Table 1**: the number of reads supporting each lncRNA in that sample (n_evidence_records), along with the number of unique regions and the start and end positions. Evidence class was determined as follows: STRONG – number of reads ≥ 10 & unique regions ≥ 3; MODERATE - number of reads ≥ 3 & unique regions ≥ 2; WEAK – number of reads ≥ 1; NONE if there are no supporting reads. To further annotate these lncRNA transcripts and distinguish them from erroneous assignments of sense coding genes, we parsed junction reads for these antisense lncRNAs from the BAM files for these 5 samples, as summarized in **Supplementary Table 2**. All sample-lncRNA combinations met the STRONG evidence classification, defined as≥ 2 junctions and> 5 reads including junctions.

### Co-fluorescent *in situ* hybridization and immunofluorescence

We visualized select noncoding RNAs (OXR1-AS1, ZFPM2-AS1, SNAP25-AS1, and MALAT1) using custom RNAscope probes (ACDbio, 323110) and the manufacturer’s instructions for co-immunofluorescence (IF) with a protease-free protocol. We obtained formalin-fixed, paraffin-embedded (FFPE) slides from the University of Edinburgh and the University of California, San Diego tissue bank through the Target ALS postmortem tissue core. RNAscope probes were stained with Opal 780 (Akoya Biosciences, FP1501001KT) at 1:3000 (TSA-DIG)/1:750 (Polaris 780) for MALAT1 and 1:500/1:125 for the other 3 probes. Target retrieval was performed for 35 minutes for MALAT1 and 1 hour for the other 3 probes. Immunofluorescence was performed using mouse anti-NeuN 1:50 (Millipore Sigma, MAB377) with donkey anti-mouse IgG Alexa Fluor 568 (Invitrogen, A10037) as well as DAPI 1:1000 (ThermoFisher, D1306). Slides were treated with TrueBlack (Biotium, 23007) for 2 minutes to reduce autofluorescence and mounted with ProLong Gold mounting media with DAPI (ThermoFisher, P36935). We imaged with an Olympus VS200 Slide Scanner using a 20x objective lens. Resultant image files (.vsi) were imported into QuPath v0.6.0.^56^ Representative images were exported to Fiji v2.16.0/1.54p to correct brightness and contrast for better visibility.^57^

## Results

### Cell type, region, and genotype-specific gene network modules by hdWGCNA

Combining studies yielded 2.3 million cells for joint analysis (1.3 million cells from Pineda et al., 325,900 cells from Li et al., and 646,987 cells from Gittings et al. dataset) (**Fig. 1A**). Data underwent unified data pre-processing and quality control filtering (see Methods), resulting in CellRanger outputs and other quality measures that overlapped in range both pre- and post-filtering (**Supplementary Fig. 5)**. This resulted in a three-count matrix, normalized independently within each dataset, for further analysis.

**Figure 1.**
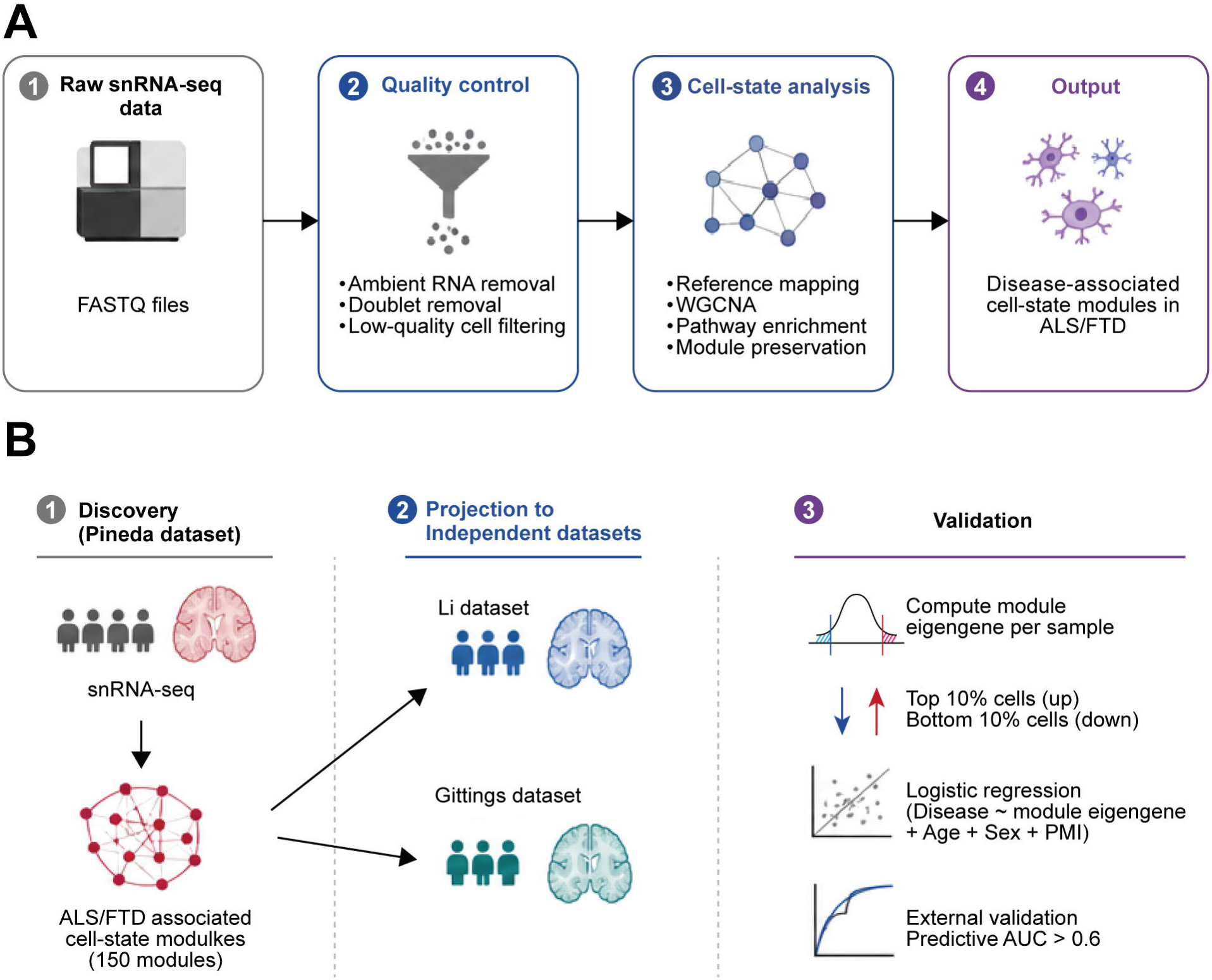
Preprocessing and analytical pipeline.

Unlike bulk RNA-seq, there are unique challenges to meta-analysis across single-cell studies, including zero-inflation and multi-layered and unaccounted sources of technical and batch effects, for example, differences resulting from tissue sample collection and handling, library preparation including rounds of PCR amplification, and sequencing equipment.^58,59^ Therefore, we interrogated the data for evidence of batch effects by comparing, at the gene level, the % cells detected and rank order of % detection, both directly and by quantile, with layer 2/3 IT excitatory neurons in the frontal cortex as an example. When comparing the three studies, only the top quartile of genes (ranked by detection frequency) showed a high degree of overlap across libraries (Jaccard index > 7%). Moreover, the index of genes ranked by abundance fell sharply below the 2^nd^ quartile (**Supplementary Fig. 6**). As a complementary measure, we compared the 5,000 most variable features (genes) per study that were extracted in data preprocessing as part of unsupervised clustering in the Seurat pipeline.^21^ We found only 3,026 of the 5,000 most variable genes (∼60%) were shared among the three datasets (**Supplementary Fig. 7**), indicating that the downstream unsupervised clustering results could be affected by features whose overall representation was study-dependent. These findings demonstrate overall non-uniformity in the relative abundance and capture of genes across three studies, driven potentially by undisclosed aspects of sample processing and library preparation, including measures potentially affecting standard differential gene expression and/or unsupervised clustering algorithms.

We then tested if differential gene expression (DGE) in one study predicted DGE in another study by examining whether the effect size and statistical significance of DGE in one study predicted similar DGE detection in the second study (see Methods). Two datasets (Pineda and Gittings) shared some differentially expressed genes (DEGs), defined as false discovery rate (FDR) < 0.05 (**Supplementary Fig. 7**), and the third dataset, from Li et al., had no significant DEGs in layer 2/3 IT neurons for FTD. Measures of DGE effect size and p-value in the Pineda dataset predicted DGE detection in the Gittings dataset using logistic regression (p < 0.05), but not vice versa. These findings demonstrate challenges to DGE reproducibility across related datasets, potentially contributed by both robust DEGs and less stable or noisy gene expression relationships.

Therefore, as an alternative approach to identifying reproducible gene expression changes across studies, we proceeded by creating cell type-specific gene expression network modules based on Weighted Gene Co-expression Network Analysis (WGCNA) using hdWGCNA^14^ (see Methods), which represents modules of co-expressed genes for more stable phenotypic gene expression that can be observed robustly across variable data types and datasets, including samples with variable gene detection. In total, 54 runs of hdWGCNA were performed using the largest dataset (14 cell types × 2 regions × 2 genotypes minus L5ET neurons in frontal cortex due to their scarcity), resulting in 492 network modules for further comparison in the first dataset.^9^ The other two datasets (Li and Gittings datasets)^10,11^ were held out for subsequent validation of module-disease relationships with logistic regression (**Fig. 1B**).

We performed module trait correlation analysis within each cell type to identify modules associated with disease status, using linear mixed-effects modeling (**Supplementary Table 3**; the network connectivity (kME) of each gene in modules is in **Supplementary Dataset 1**^60^). In total, we identified 150 cell type-specific modules that were significantly altered in ALS or FTD in the original training dataset (48 modules in ALS and 111 modules in FTD after multiple testing correction and FDR < 0.1 within the cell type; **Fig. 2A**). We next performed UMAP transformation and hierarchical clustering on the modules to obtain an overall assessment the combined study modules (**Fig. 2B-C** and **Supplementary Fig. 8-9**). When comparing modules generated within each neuronal subtype, we observed many highly similar modules based on a high degree of overlapping genes. We also observed several more unique modules, including those from parvalbumin (Pvalb) and somatostatin (Sst) inhibitory neurons. In contrast, modules generated within different glial cell types were mostly cell type-specific with limited overlapping genes. Further analysis of disease-associated modules found that bvFTD diagnosis had the greatest overall effect on glial modules, compared with ALS, which affected largely neuronal modules (**Fig. 2B-C**).

**Figure 2.**
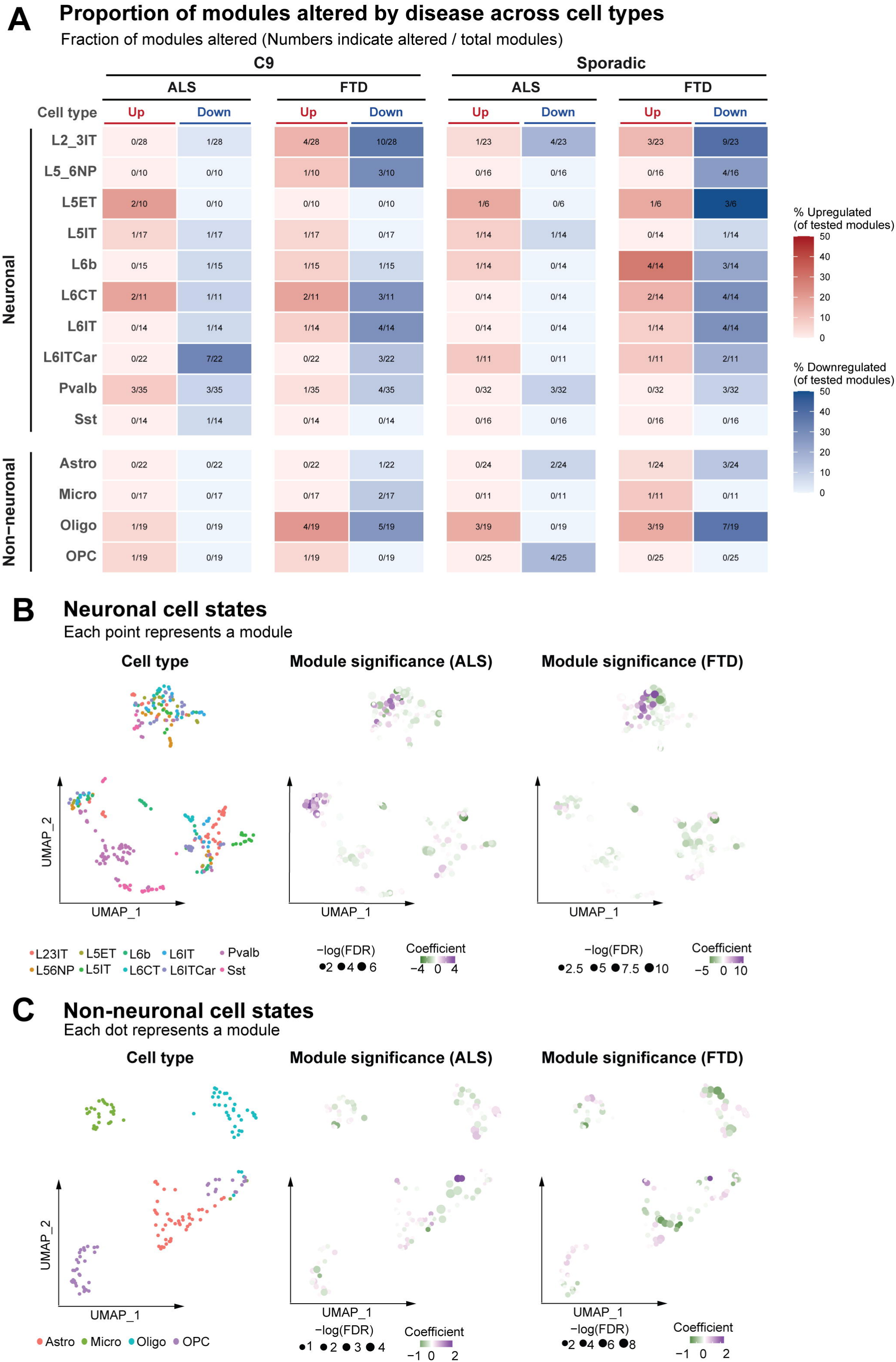
Cell type, region, and genotype-specific hdWGCNA modules. (A) Number of modules in each hdWGCNA run colored by significance with disease status. Module summarization using UMAP transformation of the network connectivity in neuronal cells (B) and non-neuronal cells (C).

### Robust disease-associated molecular phenotypes in the brain across ALS and FTD

To evaluate if the disease-associated modules in the Pineda dataset are similarly altered in the Li and Gittings snRNA-seq datasets, we implemented logistic regression predictive modeling summarized in **Fig. 1B** (see Methods). This procedure identified cell type- and region-specific disease-associated modules preserved in more than 2 datasets (**Supplementary Table 4**). Of the 150 significant modules for ALS and FTD from the Pineda dataset, 135 modules were able to distinguish ALS from FTD in the Gittings dataset, among which 24 modules were also able to distinguish ALS from FTD in the Li dataset (**Supplementary Table 5**). Among 48 ALS-associated modules in the Pineda dataset, 11 were preserved in the Li dataset (22.9%) and 9 in the Gittings dataset (18.8%). After careful inspection of each module for similarity and concatenating similar modules to module groups, 2 neuronal ALS module groups and one ALS oligodendrocyte module group were preserved across 3 datasets (ALS_up1, ALS_down1, ALS_oligo_up1) (**Fig. 3**). For 111 FTD-associated modules defined in Pineda datasets, 60 modules were preserved in the Li dataset (54%) and 54 modules in the Gittings dataset (48.6%). With stricter AUC cutoff of 0.7 and collapsing modules by similarity, there are 14 module groups preserved across 3 datasets for FTD consisted of 5 neuronal up (FTD_up1-5), 5 neuronal down (FTD_down1-5) (**Supplementary Fig. 10**), 2 oligodendrocytic up (FTD_oligo_up1-2), 1 oligodendrocytic down (FTD_oligo_down1), and 1 astrocytic down (FTD_astro_down1) module groups (**Fig. 4**). All preservation statistics analysis results are listed in **Supplementary Table 4**.

**Figure 3.**
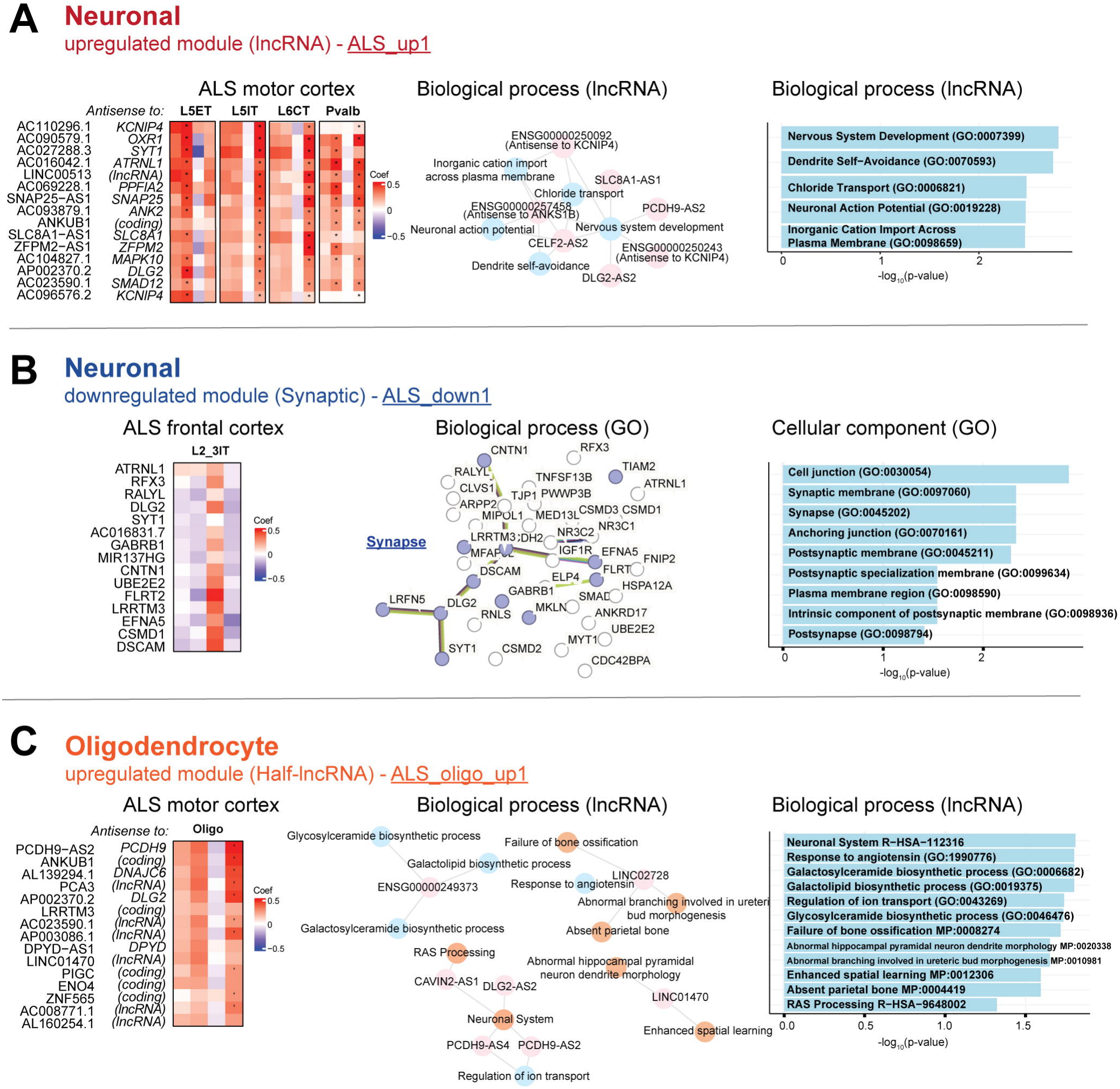
Preserved cell type-specific ALS-associated modules. (A) Neuronal upregulated module in ALS. (B) Neuronal downregulated module in ALS. In PPI network plot, blue proteins represent Synapse (GO: 0045202). (C) Oligodendrocytic upregulated module in ALS. Heatmap represents coefficient from DGE analysis using linear mixed effect models as described in Methods for top 15 module hub genes. In (A), each column represents C9_motor and Sporadic_motor in Pineda, Li_motor cortex, and Gittings_frontal cortex. In (B), each column represents C9_frontal and Sporadic_frontal from Pineda, Li_frontal, and Gittings_frontal. In (C), each column represents C9_motor and Sporadic_motor from Pineda, Li_motor, and Gittings_frontal cortex.

**Figure 4.**
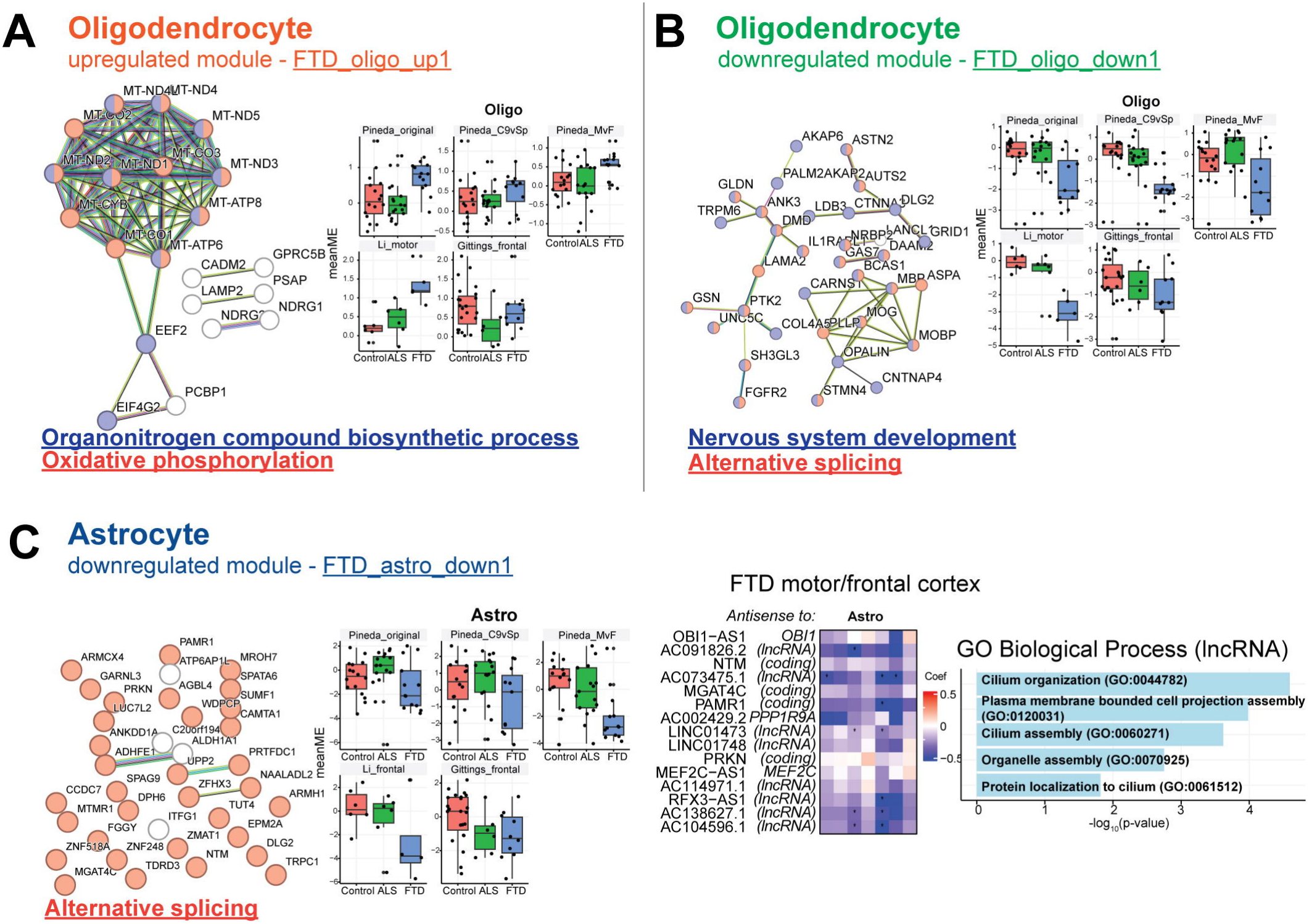
Preserved FTLD-TDP-associated glial modules. (A) Oligodendrocytic upregulated module in FTD. FTD_oligo_up1: red - Oxidative phosphorylation (GO:0006119), blue - Organonitrogen compound biosynthetic process (GO:1901566). (B) Oligodendrocytic downregulated module. FTD_oligo_down1: red – GO BP Nervous system development (GO:0007399), blue - Alternative splicing (UniProt Annotated Keywords (KW-0025)). (C) Astrocytic downregulated module. FTD_astro_down1: red – Alternative splicing (UniProt Annotated Keywords (KW-0025)). Boxplots denote average module eigengenes per sample in the specific cell type across 3 diagnosis groups (Control, ALS, and FTD). Pineda_original is the original module defined in Pineda dataset, Pineda_C9vsSp is the projected module eigengenes to corresponding genotype group, Pineda_MvF is the projected module eigengenes to the other brain region (motor cortex (M) vs frontal cortex (F)). Li_motor/Li_frontal, Gittings_frontal depict projected module eigengenes in the second dataset for validation.

While most neuronally dysregulated modules are synaptic in both ALS and FTD, with greater involvement in FTD samples, disease-distinctive profiles are mainly driven by glial and lncRNA features. The only preserved glial module in ALS was ALS_oligo_up1, which is half lncRNA (21 genes) and half protein-coding gene (28 genes) module (**Fig. 3C**). The lncRNAs are enriched for galactolipid synthesis genes and ion transport regulation and shares 7 genes (AC093879.1 – antisense to ANK2, AP002370.2 – antisense to DLG2, AC023590.1 – antisense to SMAD12, PCDH9-AS2 – antisense to PCDH9, AC098617.1 – antisense to TMEFF2, ANKUB1, and PDE5A) with another neuronal up module (ALS_up1), most of which are consisted of lncRNA antisense to coding genes as described below. While the majority of ALS_up1 is noncoding, the top 30 shared genes in this module group also include 3 coding genes involved in protein quality control and inflammation (ANKUB1, IL7, PDE5A). FTD showed more significantly altered glial modules in the first Pineda dataset’s module-trait correlation analysis; however, preservation analysis collapsed these into 3 oligodendrocytic and 1 astrocytic modules. Oligodendrocytes in FTD brains showed upregulated oxidative phosphorylation (Oligo_Sp_motor_Oligo4, **Fig. 4A**, mostly MT- mitochondrial genes) and Nod-like receptor signaling pathway (Oligo_Sp_motor_Oligo10 – small, top hub gene is NEAT1), and downregulation of nervous system development genes (Oligo_C9/Sp_motor/frontal_Oligo3 – including MBP, MOBP, and MOG) (**Fig. 4B**). The astrocytic down module (FTD_astro_down1) is dominated by lncRNAs, either intergenic or antisense to protein-coding genes. Genes were associated with ciliopathies in this module (**Fig. 4C**).

### LncRNA expression profiles differentiate ALS from FTD brains

Two of the three robust, reproducible modules in ALS brains were enriched for lncRNAs. Top 29 lncRNAs mostly antisense to protein-coding genes were reproducibly identified in deep-layer excitatory neurons and parvalbumin inhibitory neurons (ALS_up1 – **Fig. 3, Supplementary Table 6**). These lncRNAs are frequently antisense to synaptic and stress genes (**Supplementary Fig. 9**). These transcripts were independently produced and enriched in ALS in the Gittings datasets’ L5ET neurons (**Supplementary Fig. 12 and 13**). Interestingly, a similar lncRNA-enriched module was reproducibly downregulated in the frontal cortex of FTD (L2_3IT_Sp_frontal_L2_3IT3). Similar opposite-direction expression changes of lncRNAs were also observed in oligodendrocytes (Oligo_Sp_frontal_Oligo6, **Supplementary Fig. 14**). Astrocytic lncRNA decrease was specific to FTD (FTD_astro_down1, **Fig. 4**). To ensure these lncRNAs were detected as products of true alignment, we inspected BAM files from 5 randomly selected representative samples. Most of these antisense reads are both annotated as exonic regions of the antisense RNA according to the GENCODE v32 annotation and supported by multiple junction reads and single nuclear RNAseq libraries, making it unlikely to be artifacts from 10X 3’ v3 sequencing (**Supplementary Fig. 11, 15 and 16, Supplementary Table 1 and 2; Supplementary Table 7** shows antisense lncRNAs and parent sense genes). At the single cell level, there is no consistent correlation between the expression of the sense parent protein-coding gene and the antisense RNA gene for ALS_up1, consistent with their distinct annotated promoters (GENCODE v32) (**Supplementary Fig. 17 and 18**). All sense parent coding genes are longer than other protein-coding genes in the genomic background (**Supplementary Fig. 19**). These findings suggest that antisense gene co-expression may be dysregulated through a distinct mechanism compared with the coding strand. To verify that the module’s lncRNA hub genes are detected in neurons in ALS tissue, we performed RNAscope *in situ* hybridization with immunofluorescence for 4 representative lncRNAs (MALAT1, OXR1-AS1, SNAP25-AS1, and ZFPM2-AS1). We captured both low- and high-signal puncta within neurons from the motor cortex, testing MALAT1, OXR1-AS1, and SNAP25-AS1 (**Supplementary Fig. 20**). Variable tissue-to-tissue sensitivity and fixation effects on RNAscope signal limited further case vs. control quantitative comparisons. Nevertheless, these results support expression of these long noncoding RNAs in neurons in the ALS motor cortex.

Because ALS/FTD causative pathogenic genes include group of RNA-binding proteins (RBP), we examined enrichment of RBP binding sites derived from the human brain ENCORI and POSTAR3 CLIP database in the preserved modules, split into protein-coding modules, lncRNAs from lncRNA-enriched modules, sense parent gene counterpart, and protein-coding residual genes from combined lncRNA+protein-coding modules (**Fig. 5**).^32–39^ We tested enrichment against length-matched control genes from the background for protein-coding genes and lncRNA genes, respectively. We observed the highest enrichment of TDP-43 binding sites in sense parent genes of ALS_up1 lncRNAs and ALS_down1. This is consistent with TDP-43’s established preference for long, intron-rich neuronal transcripts and suggests that aberrant antisense transcription in ALS preferentially occurs at TDP-43-regulated neuronal loci, rather than reflecting direct enrichment of TDP-43 binding to the antisense RNAs themselves. FUS binding sites were enriched in both ALS and FTD neuronal and oligodendrocytic preserved modules. Taken together, the ALS-upregulated neuronal module includes predominantly transcripts directly bound by TDP-43 in human brain data ^32,34^ and variably represents aspects of neuronal functional-output programs controlling synaptic transmission, excitability, axonal integrity, and RNA regulation.

**Figure 5.**
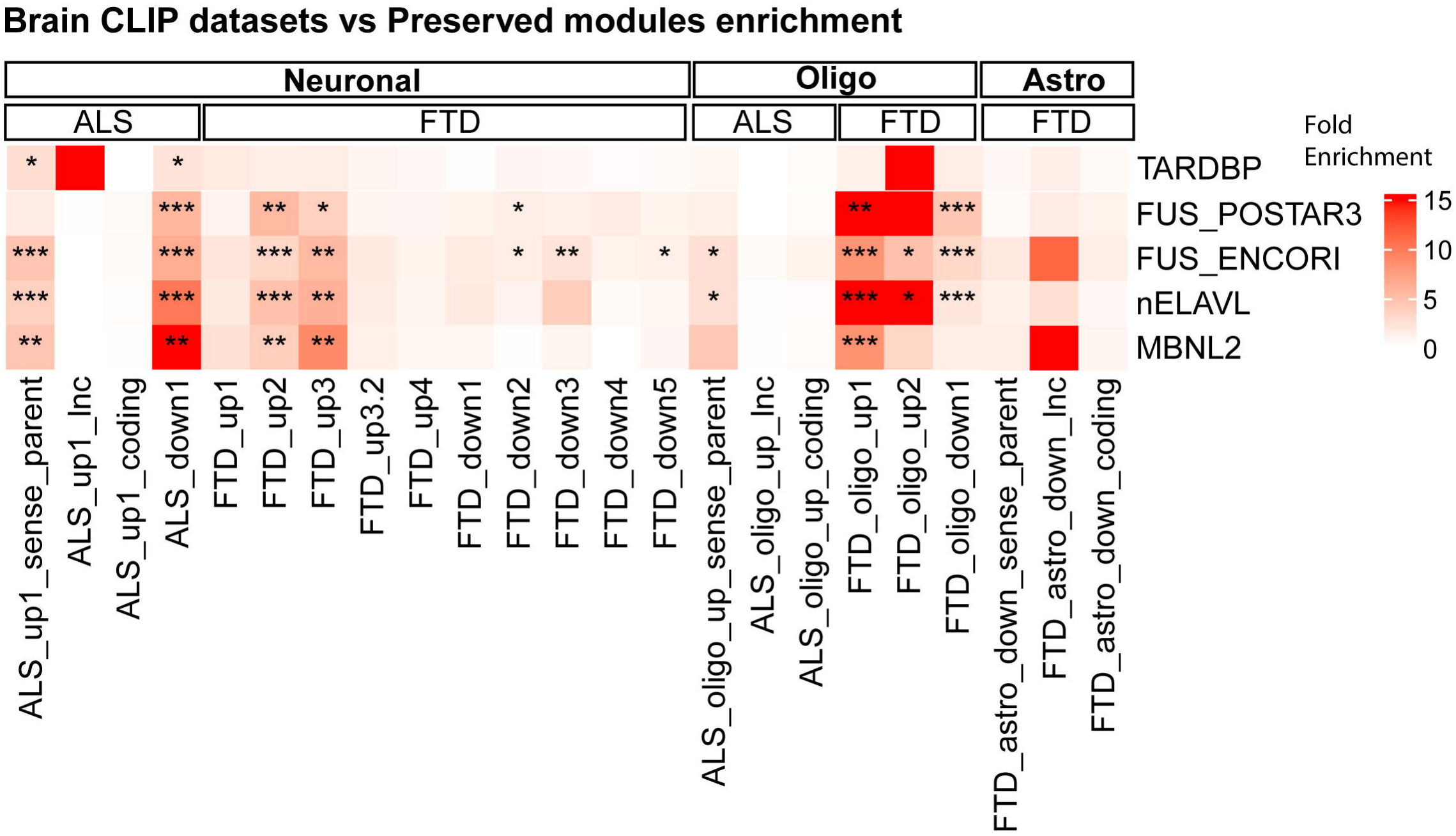
Enrichment of RBP binding sites in sense-parent genes, lncRNAs, and protein coding genes among the preserved disease-associated modules. Fold enrichment and *p* values are derived from label permutation test (n=10,000) with length-matched control genes in individual background gene pools (lncRNAs and protein-coding genes). Mutliple testing correction was performed within each module across different RBP datasets using the Benjamini-Hochberg method. * - FDR < 0.05; ** - FDR < 0.01; *** - FDR < 0.001.

### In vitro disease models fail to capture most of the molecular traits derived from the ALS/FTD postmortem brain tissues

To assess for functional relationships of the preserved modules to TDP-43 dysfunction, we tested whether module hub genes are differentially expressed in cell models with engineered TDP-43 dysfunction. We used previously published RNAseq datasets of cultured neuronal cells with TDP-43 perturbation, including NGN2-knockin and NGN2-free induced cortical excitatory neurons corresponding upper motor neurons and spinal lower motor neurons.^40–44^ Only three downregulated neuronal modules in FTD were significantly correlated with differential gene expression with TDP-43 knockdown (FDR < 0.05) (Methods, **Fig. 6, Supplementary Table 8**). Specifically, module-gene connectivity scores within FTD_down1, FTD_down2, and FTD_down5 were significantly correlated with TDP-43 knockdown DEGs in iPSC-derived spinal lower motor neurons (iMNs) and human embryonic stem cell-derived NGN2 overexpression cortical excitatory neurons (FDR < 0.01).^41–43^ FTD_down5 was also correlated with TDP-43 negative / NeuN positive nuclei from sorted bulk RNA sequencing with C9FTD/ALS patients (**Fig. 6**).^45^ Even though these models are not direct model systems for astrocytes and oligodendrocytes, FTD_astro_down1 was correlated with an inducible cytoplasmic translocation model of TDP-43 in iMNs,^44^and FTD_oligo_down1 was correlated with a TDP-43 KD iMN model (**Supplementary Fig. 21**).^42^ Therefore, a subset of the FTD neuronal program, particularly FTD_down1, FTD_down2, and FTD_down5, resembles the transcriptional response to TDP-43 loss-of-function. However, none of the preserved modules in ALS correlated with TDP-43 dysfunction models. The ALS_up1 lncRNA module also does not align with changes associated with a disturbance in nonsense-mediated decay by UPF1 knockdown, which was recently reported to be accompanied by TDP-43 dysfunction.^42^ These findings implicate that while ALS and FTD share neuropathological phenotypes and genetic causes, disease mechanisms surrounding TDP-43 dysfunction may be distinct, and current iMN TDP-43 KD models do not capture cell type-specific ALS-related transcriptomic signatures.

**Figure 6.**
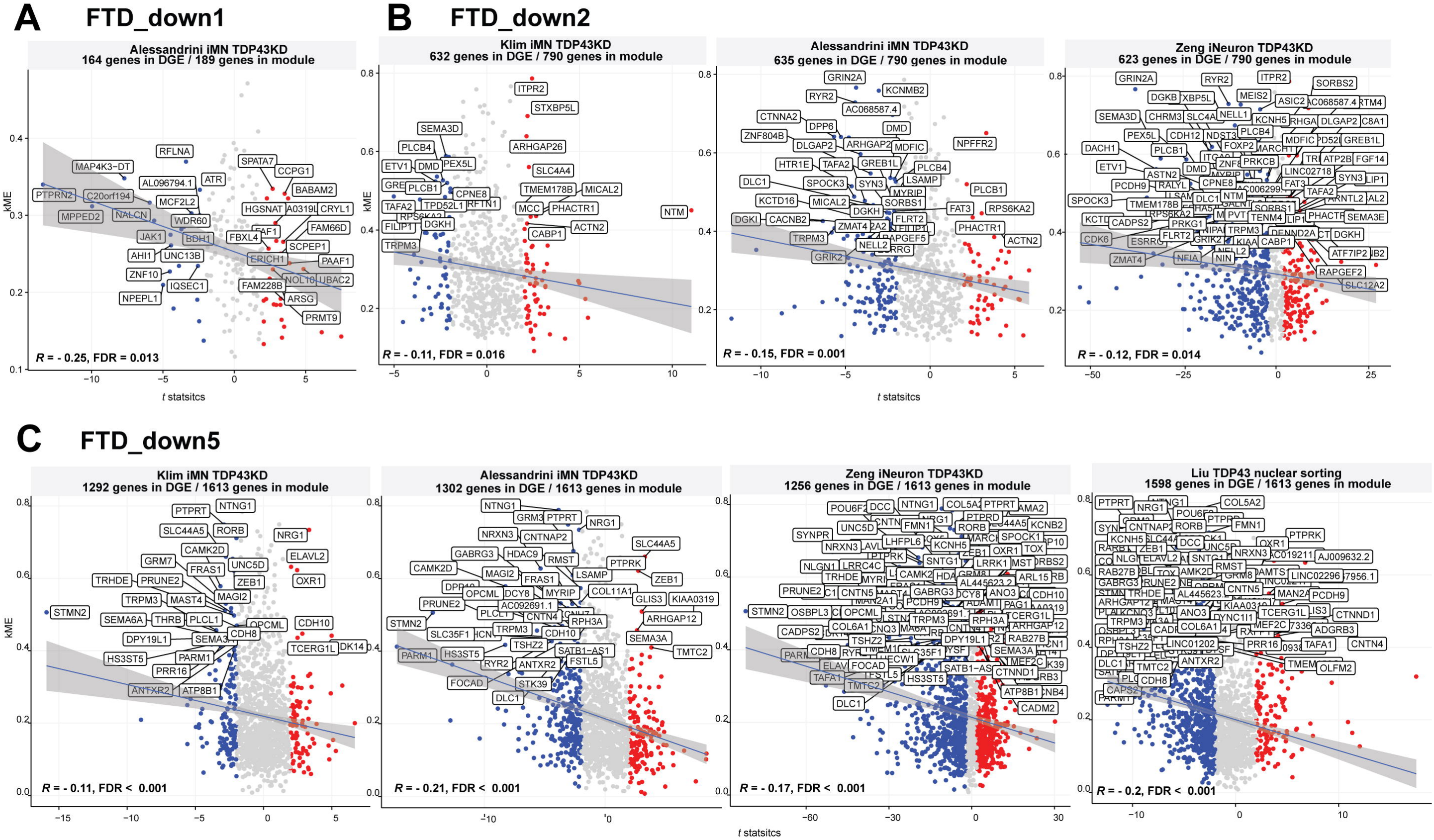
Association with TDP-43 dysfunction and neuronal disease-associated changes in FTD brains. Significant correlation between *t*-statistics from differential gene expression analysis of TDP-43 perturbation in iPSC-derived neurons and network connectivity (kME) of reproducible neuronal modules from ALS/FTD postmortem brain snRNAseq datasets. Red points denote upregulated DEGs and blue points denote downregulated DEGs. Spearman correlation coefficients between t-statistics and kME are shown; FDR was calculated with Benjamin-Hochberg correction across 8 modules tested for each study. (A) FTD_down1, (B) FTD_down2, and (C) FTD_down5. (A) Alessandrini et al. dataset with |*t*-statistics| > 1.96 for better visibility. Subtitles of each scatter plot denote the number of genes shared between the module and the DGE input / total number of genes in the module.

### The most clinically manifesting regions in ALS and bvFTD have unique transcriptomic signatures despite shared TDP-43 pathology

While ALS and bvFTD are typically considered to form a continuous disease spectrum, the most important disease-defining symptoms are different: ALS is defined by muscle weakness from lower motor neuron damage, and bvFTD is characterized by regional dysfunction in the frontal and temporal lobes with corresponding executive and memory impairment. Even though previous studies report that up to 50 % of ALS patients have subtle cognitive impairment only detected by sophisticated cognitive testing, most pure ALS patients do not suffer from overt function-limiting cognitive impairment like bvFTD patients.^61^ Clinical upper motor neuron signs are necessary for diagnosis of ALS; however, neuropathological localization of clinical upper motor neuron signs is poorly understood to date, as it does not necessarily correspond directly to Betz cells in the motor cortex.^62^ Furthermore, spinal cord LMNs are difficult to characterize using the snRNAseq technique primarily because of their scarcity.^63,64^ Thus, to elucidate the relationship between transcriptome changes of cortical neurons and spinal LMNs in ALS, we asked if the cortical neuronal transcriptomic changes reproducibly identified in this study align with those of spinal cord LMNs previously characterized by laser microscopy dissection in ALS.^46–49^ ALS neuronal modules defined in this brain meta-analysis and the LMN transcriptome did not correlate with each other (**Supplementary Table 8**), suggesting that upper motor neurons in the brain and lower motor neurons in the spinal cord in ALS undergo different pathophysiology during ALS progression. Furthermore, in ALS neuropathology, TDP-43 pathology is easier to identify in spinal cord LMNs although these LMNs are considered to die off and disappear with advanced disease, whereas in the cortex it is harder to identify than FTLD-TDP.^65,66^ Therefore, neuropathologically corresponding cell types with TDP-43 pathology in ALS and FTLD-TDP in most clinically involved regions are spinal cord LMNs in ALS and cortical neurons in FTLD-TDP. However, FTLD-TDP-associated cortical neuronal modules did not align with the spinal cord LMN transcriptome laser microscopy dissection (**Supplementary Table 8**). These findings suggest that while TDP-43 pathology is shared between ALS and FTLD-TDP, the transcriptomic changes in affected neurons are differ across distinct neuronal subpopulations in the central nervous system.

## Discussion

In this study, we present differences across single-nucleus RNA-seq datasets generated in independent studies and describe data-structure relationships that limit traditional data-integration methods used for bulk RNA-seq when comparing across studies. We present a strategy of module generation and cross-study logistic regression train-and-test iteration to identify more robust disease traits from structurally dissimilar single-nucleus RNA-seq count matrices. We identified reproducible, disorder-distinct modules. We leveraged this approach to define cell type-specific and disease-associated transcriptomic changes using hdWGCNA, a factor-based method on an adjacency matrix, in the largest publicly available ALS/FTD snRNA-seq dataset (Pineda dataset) and then tested their preservation using predictive logistic modeling in other smaller datasets.^9–11^ This procedure identified reproducible gene expression network modules across different datasets that are altered in ALS and FTD. Importantly, these robust molecular traits were not similarly reproduced in datasets derived from anatomically distinct regions, such as ALS lower motor neuron transcriptomes, underscoring the importance of anatomically matched comparisons across studies. We further leveraged these findings to verify that bvFTD has more robust, cell-type-diverse modules than ALS in the motor and frontal cortex, as observed across multiple independent datasets. Overall, these findings align with expectations that glial and neuronal involvement may be more abundant in the bvFTD frontal lobe and relatively restricted in ALS to the spinal cord. Moreover, our analysis demonstrates that reproducible molecular traits of disease differ by brain region, cell type, and disorder, consistent with the differential anatomical and cellular involvement of ALS and bvFTD.

In ALS, we identified reproducible noncoding RNA-enriched modules in excitatory neurons, Pvalb inhibitory neurons, oligodendrocytes, and one synaptic-downregulated module. The ALS_up1 module was ALS-specific and largely composed of antisense long non-coding RNAs that are located within the introns of exceptionally long neuronal genes. TDP-43 binds these parent genes but is not enriched on the antisense strand in strand-aware CLIP data, and ALS_up1 expression is not altered in TDP-43 knockdown neurons, suggesting that the antisense expression may not be directly regulated by TDP-43, or the iPSC-derived neuronal models do not capture the full spectrum of the transcriptomic aberration from TDP-43 dysfunction. Moreover, sense and antisense lncRNA genes did not correlate in expression, and the antisense lncRNA genes have transcription start sites independent of the sense parent gene. In FTD, we identified neuronal module changes that align with gene expression changes observed in iPSC models of TDP-43 loss of function, as well as more widespread synaptic gene expression changes and glial involvement in oligodendrocytes and astrocytes. Overall, these findings suggest that focusing on TDP-43 loss of function may preferentially capture FTD-related disease outcomes and not ALS, coinciding with the fact that, despite TDP-43 pathology being a pathological hallmark of ALS and the FTLD-TDP spectrum, FTLD and FTLD-ALS cases have a much higher TDP-43 pathology burden, and it is harder to identify in ALS brain samples.^65^ Accordingly, recent efforts to characterize TDP-43 pathology-related transcriptomic signatures, such as Liu et al., in which NeuN and TDP-43 FANS sorting was performed on FTLD/ALS cases for bulk RNAseq, were dominated by FTLD and FTLD-ALS cases with C9orf72 hexanucleotide repeat expansion.^45^

Consequently, focusing on TDP-43 pathology in the brain may skew observations more toward FTLD-TDP than ALS. TDP-43 pathology is more readily identifiable in surviving lower motor neurons in the spinal cord of ALS patients; however, the transcriptomic signatures of these lower motor neurons do not match those of neurons in the motor cortex with ALS, nor neuronal modules from FTLD-TDP brains that have a higher TDP-43 pathology burden, implying that while TDP-43 pathology is shared between cortical neurons in FTLD-TDP and lower motor neurons in ALS, transcriptomic signatures may be different between these two neuronal populations. While this study cannot directly correlate the presence of TDP-43 pathology and the ALS-associated signature at single-cell resolution in the brain, our data support the notion that cortical neurons in the brain and spinal cord lower motor neurons may undergo different pathological processes in ALS in these two distinct anatomical regions. Based on our findings, even though the LMN transcriptome from laser microscopy dissection is restricted by the technical limitation due to likely contamination of surrounding glial cells, it is possible that cellular transcriptomic alterations are distinct between spinal cord LMNs in ALS and cortical neurons in FTLD-TDP even with similar TDP-43 pathology burden.

Limitations of the current study include (1) relatively small number of total sample size even after aggregating all 3 studies, (2) lack of control in the size of network modules in each run of hdWGCNA, posing the possibility that larger modules may be composite of smaller modules in different runs, (3) arbitrary cutoff that defines preservation of modules across different datasets, (4) limited inclusion of sporadic ALS/FTD cases, and (5) lack of spinal cord samples. We believe our results, technical considerations, and strategies for more effective data integration across single-nucleus RNA-seq studies are relevant. We systematically prioritized transcriptomic changes by their reproducibility and predictive power across independent studies to define robust cell states that are shared across disorders or distinguish individual diseases. This approach moves beyond study-specific differential expression to identify, for the first time, reproducible disease-associated single-nucleus modules that generalize across independent human brain datasets. These modules provide a framework for confidently selecting human disease tissue phenotypes for mechanistic modeling, experimental validation, and biomarker development, addressing a major barrier to translating snRNAseq findings: substantial cross-study variability.

The scientific value of single-nucleus RNA-seq studies in revealing neuropathological traits and molecular drivers of disease is clear. As the field expands, strategies such as those presented here to address cross-study data integration challenges are important for scaling up both data generation and integrative data modeling.

## Data availability

All datasets used in this study are publicly available as following: Pineda et al. dataset - NIH NCBI Sequence Read Archive (SRA) under BioProject accession PRJNA1073234^9^; Li et al. dataset - NCBI Gene Expression Omnibus repository under the accession code GSE219281^10^; Gittings et al dataset - Synapse (syn45351388; 10.7303/syn45351388)^11^; TDP-43 knockdown (KD) in SH-SY5Y cells (GSE122069)^40^; TDP-43 KD in iPSC-derived motor neurons (GSE121569, GSE122069)^41,42^; TDP-43 KD in NGN2-induced iNeurons (GSE252892)^43^; endogenous tagging and induced TDP-43 cytosolic translocation in iPSC-derived motor neurons (GSE290436)^44^; TDP-43 sorted nuclei from FTLD-TDP brains (GSE126543)^45^; laser microscopy dissection of human spinal motor neurons (GSE76220, GSE115130, GSE76514, GSE93939)^46–48^; FUS KD in iPSC-derived motor neurons as well as FUS R521G mutant lines (GSE77702).^50^ RBP binding sites data were parsed from ENCORI database (https://rnasysu.com/encori/tutorialAPI.php) and POSTAR3 (http://111.198.139.65/RBP.html).^32,33^ **Supplementary Dataset 1** is deposited in Zenodo (DOI: 10.5281/zenodo.25556226). The dataset is currently under restricted access during peer review and is available to editors and reviewers via a confidential access link. Public access will be enabled upon publication of the article.

## Code availability

All code that produced the presented results will be deposited on GitHub by the time of publication.

## Acknowledgements

I thank Drs. Sen Ma, Xia Han, and Rita Cantor for advice on bioinformatic analysis; Drs. Tao Zhang and Mikhail Melnik for experimental technical support; and Vivianne Mitri and Anita Hermann for managing the wet laboratory and ensuring the smooth conduct of the research. I would also like to thank the Translational Pathology Core Laboratory and the Brain Mapping Center at UCLA, as well as the Microscopy Core at the UCSD School of Medicine. Lastly, I would like to thank all participants of the brain bank affected by ALS and FTD, as well as their families, for their critical contribution to ALS research. Mai Yamakawa was at the UCLA Department of Neurology during the majority of the work described in this paper, but is currently at the UCSD Department of Neurosciences; Alex Meng and Kailee Ong were at the UCSD Department of Neurosciences at the time of the work; Alex Meng has moved to McGill University Department of Human Genetics and Kailee Ong to The Valley College of Osteopathic Medicine.

## Supplementary material

### Supplementary Figure legends

**Supplementary Figure 1. Histogram of original and imputed PMI.** (A) Pineda and (B) Li datasets; from left to right, the original PMI, imputed PMI with LASSO algorithm, the original PMI per disease group, and the imputed PMI with LASSO algorithm.

**Supplementary Figure 2. Density plots of the number of UMIs across three studies per cell type.** The number of UMIs was log-transformed. Sample “JHU123” from Gittings dataset was removed from visualization as this sample was sequenced multiple times as an internal control.

**Supplementary Figure 3. Density plots of the number of genes across three studies per cell type.** The number of genes was log-transformed. Sample “JHU123” from Gittings dataset was removed from visualization as this sample was sequenced multiple times as an internal control.

**Supplementary Figure 4. Density plots of the percentage of mitochondrial genes across three studies per cell type.** The percentage of mitochondrial genes was log-transformed. Sample “JHU123” from Gittings dataset was removed from visualization as this sample was sequenced multiple times as an internal control.

**Supplementary Figure 5. QC values from CellRanger alignment across the 3 studies.** Boxplots of (A) estimated number of cells, (B) reads mapped to genome, and (C) total genes detected per library across the 3 studies, and (D) MDS plot of all CellRanger QC metrics per library across the 3 dstudies.

**Supplementary Figure 6. Proportion of intersect genes / union genes within the quartile range across libraries.** Points on the quartile (0.25, 0.5, 0.75, and 1) represents the Jaccard index of genes across libraries in the range between the quartile and one below.

**Supplementary Figure 7. Venn diagram of variable features and differentially expressed genes in three snRNAseq datasets.** (A) Venn diagram of 5,000 variable features of frontal cortex layer 2/3 IT neurons from the three datasets. (B) Venn diagram of differentially upregulated genes in C9FTD vs control frontal cortex layer 2/3 IT neurons in Pineda and Gittings data. (C) Venn diagram of differentially downregulated genes in C9FTD vs control frontal cortex layer 2/3 IT neurons in Pineda and Gittings data.

**Supplementary Figure 8. Hierarchical clustering of neuronal modules.** Mean_UMI represents the mean of the number of UMIs in the top 20 percentile cells rankled by the module eigengene. Mean_mt is the mean of the percentage of mitochondrial genes in the top 20 percentile cells rankled by the module eigengene. * - FDR < 0.1 from module trait correlation analysis with linear mixed effect models.

**Supplementary Figure 9. Hierarchical clustering of nonneuronal modules.** Mean_UMI represents the mean of the number of UMIs in the top 20 percentile cells rankled by the module eigengene. Mean_mt is the mean of the percentage of mitochondrial genes in the top 20 percentile cells rankled by the module eigengene. * - FDR < 0.1 from module trait correlation analysis with linear mixed effect models.

**Supplementary Figure 10. Preserved FTLD-TDP-associated neuronal modules.** (A) Neuronal upregulated modules in FTD. FTD_up1, 2, 4, and 5. In PPI network plot of FTD_up2, red represents Transcription regulator complex (GO:0005667), and blue represents Nuclear lumen (GO:0031981); In FTD_up4, blue represents Synaptic membrane (GO:0097060); In FTD_up5, yellow represents Postsynapse (GO:0098794). (B) Neuronal downregulated modules in FTD. FTD_down1-5. In FTD_down1, green – GOCC Cytoplasmic region (GO:0099568), blue – Alternative splicing (UniProt Annotated Keywords (KW-0025)). For FTD_down2, red – GOBP Cell Adhesion (GO:0007155), blue – GOCC Synapse (GO:0045202). For FTD_down3, red - The activation of arylsulfatases (Reactome pathways, HSA-1663150), blue - Ciliopathies (WikiPathways, WP4803), yellow - Alternative splicing (Annotated Keywords (UniProt) - KW-0025). In FTD_down5, red denotes Cell-cell adhesion (GO:0098609), and blue denotes Modulation of chemical transmission of synapse (GO:0050804). Boxplots denote average module eigengenes per sample in the specific cell type across 3 diagnosis groups (Control, ALS, and FTD). Pineda_original is the original module defined in Pineda dataset, Pineda_C9vsSp is the projected module eigengenes to corresponding genotype group, Pineda_MvF is the projected module eigengenes to the other brain region (motor cortex (M) vs frontal cortex (F)). Li_motor/Li_frontal, Gittings_frontal depict projected module eigengenes in the second dataset for validation.

**Supplementary Figure 11. Structure of the antisense lncRNAs in relation to the sense parent protein-coding genes in ALS_up1.**

**Supplementary Figure 12. Network plots of top 20 hub genes of the ALS neuronal noncoding RNA module and a module from independent WGCNA with Gittings dataset.**

**Supplementary Figure 13. Mean module eigengene per sample for ALS_up1 across different studies.** Y axis represents average module eigengene per sample in the cell type.

**Supplementary Figure 14.** Disease residual of Oligo_Sp_frontal_Oligo6 (half lncRNA oligodendrocyte module).

**Supplementary Figure 15.** Structure of the antisense lncRNAs in relation to the sense parent protein-coding genes in ALS_oligo_up1.

**Supplementary Figure 16.** Structure of the antisense lncRNAs in relation to the sense parent protein-coding genes in FTD_astro_down1.

**Supplementary Figure 17.** Correlation between the expression levels of synaptic sense parent protein-coding genes and antisense lncRNAs at single cell level. These are L6b neurons in the motor cortex of control, sporadic ALS, and sporadic FTD cases. Each sample is colored with respective linear regression lines.

**Supplementary Figure 18.** Spearman correlation coefficients of the expression levels of synaptic sense parent protein-coding genes and antisense lncRNAs per sample across the diagnosis groups. These are L6b neurons in the motor cortex of control, sporadic ALS, and sporadic FTD cases. Cells with no expression of each gene are excluded. *P*-values are derived by Kruskal-Wallis test and not corrected for multiple testing.

**Supplementary Figure 19.** The sense parent genes of lncRNAs in ALS_up1, ALS_oligo_up1, and FTD_astro_down1 have longer gene width than other protein coding genes.

**Supplementary Figure 20.** L**n**cRNAs **are present in neurons from control and sporadic ALS motor cortex.** Representative images from Co-FISH-IF are shown for 3 select noncoding RNAs. Scale bars denote 50 μm. The table show the numbers of cases that the noncoding RNA was detected among the total number of cases that were stained for the 4 selected noncoding RNA.

**Supplementary Figure 21. Association with TDP-43 dysfunction and glial disease-associated changes in FTD brains**. Significant correlation between *t*-statistics from differential gene expression analysis of TDP-43 perturbation in iPSC-derived neurons and network connectivity (kME) of reproducible neuronal modules from ALS/FTD postmortem brain snRNAseq datasets. Red points denote upregulated DEGs and blue points denote downregulated DEGs. Spearman correlation coefficients between t-statistics and kME are shown; FDR was calculated with Benjamin-Hochberg correction across 8 modules tested for each study. Subtitles of each scatter plot denote the number of genes shared between the module and the DGE input / total number of genes in the module.

### Supplementary Table titles

**Supplementary Table 1.** Summary of evidence for antisense lncRNAs in ALS_up1, ALS_oligo_up1, and FTD_astro_down1 with transcript reads.

**Supplementary Table 2**. Summary of evidence for antisense lncRNAs in ALS_up1, ALS_oligo_up1, and FTD_astro_down1 with transcript junction reads.

**Supplementary Table 3.** Coefficients and adjusted p values from module trait correlation analysis with linear mixed effect models.

**Supplementary Table 4.** Module preservation analysis with prediction using logistic regression model comparing controls and disease (ALS or FTD).

**Supplementary Table 5.** Module preservation analysis with prediction using logistic regression model comparing ALS and FTD.

**Supplementary Table 6.** List of noncoding RNA modules increased in ALS brain samples.

**Supplementary Table 7.** Genomic mapping of sense parent genes for lncRNAs in ALS_up1, ALS_oligo_up1, and FTD_astro_down1.

**Supplementary Table 8.** Pearson correlation test between module connectivity (kME) and *t*-statistics in perturbation datasets. Dataset names start with the last name of the first author or the reference. ConcordantDirection shows whether the direction of the change for the module (up or down) is the same as the sign of *t*-statistics from the perturbation datasets.

**Supplementary Dataset 1.** Network connectivity (kME) of each gene for each module.

