## Supplementary figures and images for "Reproducible ALS- and FTD-Specific Transcriptomic Changes: A Brain snRNA-seq Meta-Analysis"

### Supplementary Figure 1

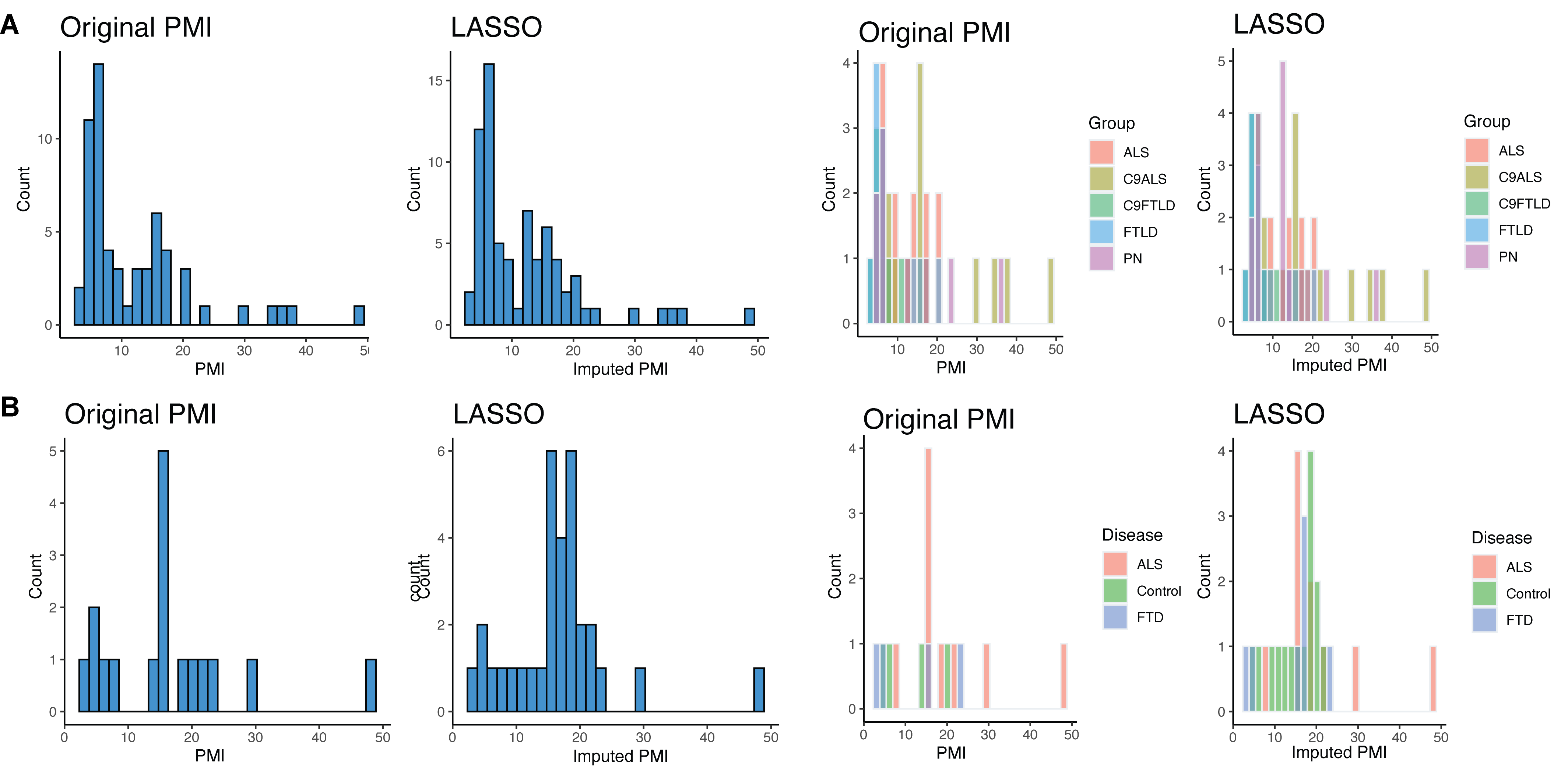

### Supplementary Figure 2

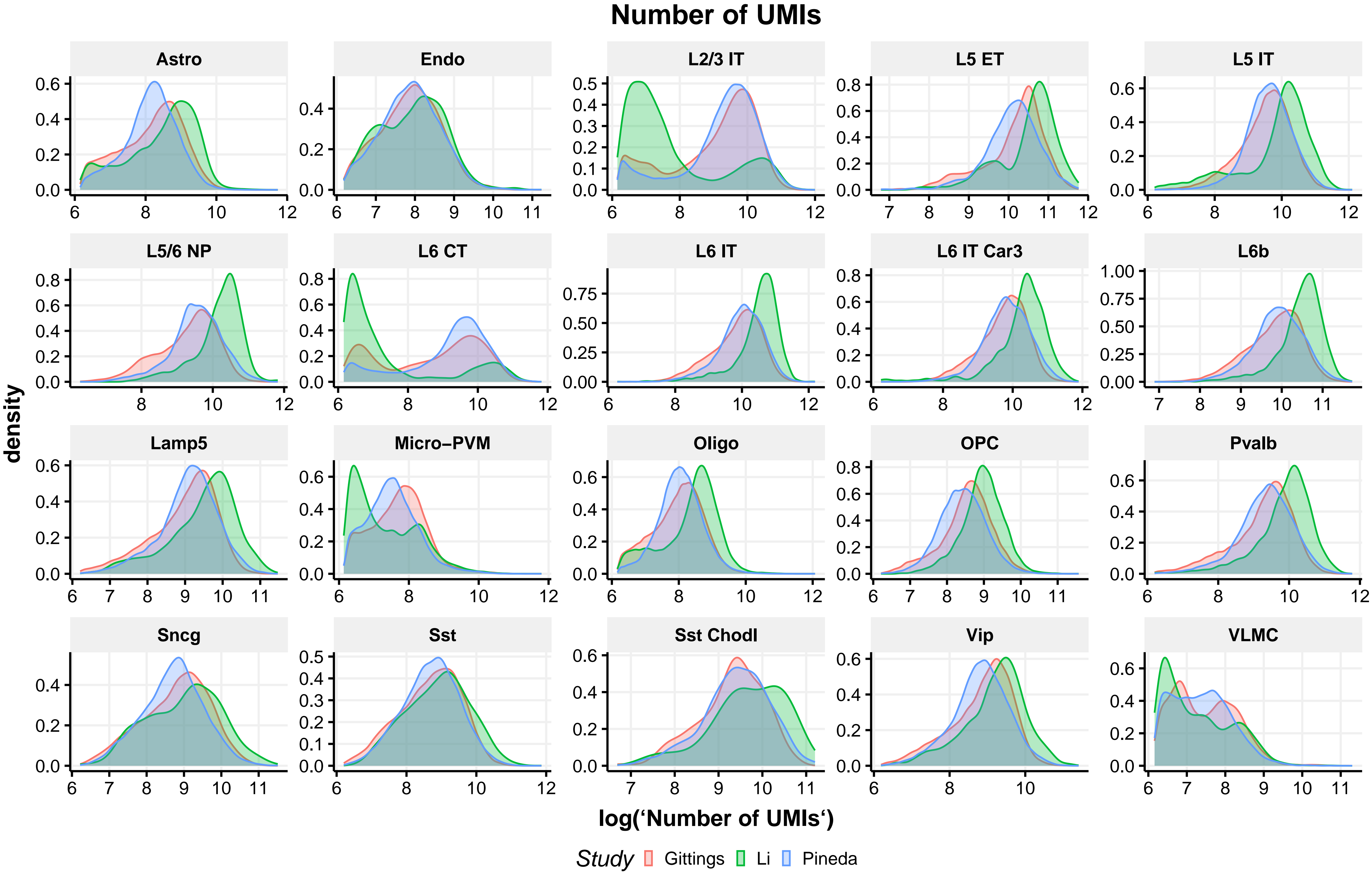

Number of UMIs
density
Astro
0.0 0.2 0.4 0.6
6 8 10 12
Endo
0.0 0.2 0.4
6 7 8 9 10 11
L2/3 IT
0.0 0.1 0.2 0.3 0.4 0.5
6 8 10 12
L5 ET
0.0 0.2 0.4 0.6 0.8
7 8 9 10 11 12
L5 IT
0.0 0.2 0.4 0.6
6 8 10 12
L5/6 NP
0.0 0.2 0.4 0.6 0.8
8 10 12
L6 CT
0.0 0.2 0.4 0.6 0.8
6 8 10 12
L6 IT
0.00 0.25 0.50 0.75
6 8 10 12
L6 IT Car3
0.0 0.2 0.4 0.6 0.8
6 8 10 12
L6b
0.00 0.25 0.50 0.75 1.00
7 8 9 10 11
Lamp5
0.0 0.2 0.4 0.6
6 7 8 9 10 11
Micro–PVM
0.0 0.2 0.4 0.6
6 8 10 12
Oligo
0.0 0.2 0.4 0.6
6 8 10 12
OPC
0.0 0.2 0.4 0.6 0.8
6 7 8 9 10 11
Pvalb
0.0 0.2 0.4 0.6
6 8 10 12
Sncg
0.0 0.2 0.4
6 7 8 9 10 11
Sst
0.0 0.1 0.2 0.3 0.4 0.5
6 8 10 12
Sst Chodl
0.0 0.2 0.4 0.6
7 8 9 10 11
Vip
0.0 0.2 0.4 0.6
6 8 10
VLMC
0.0 0.2 0.4 0.6
6 7 8 9 10 11
log(‘Number of UMIs‘)
Study
Gittings
Li
Pineda

### Supplementary Figure 3

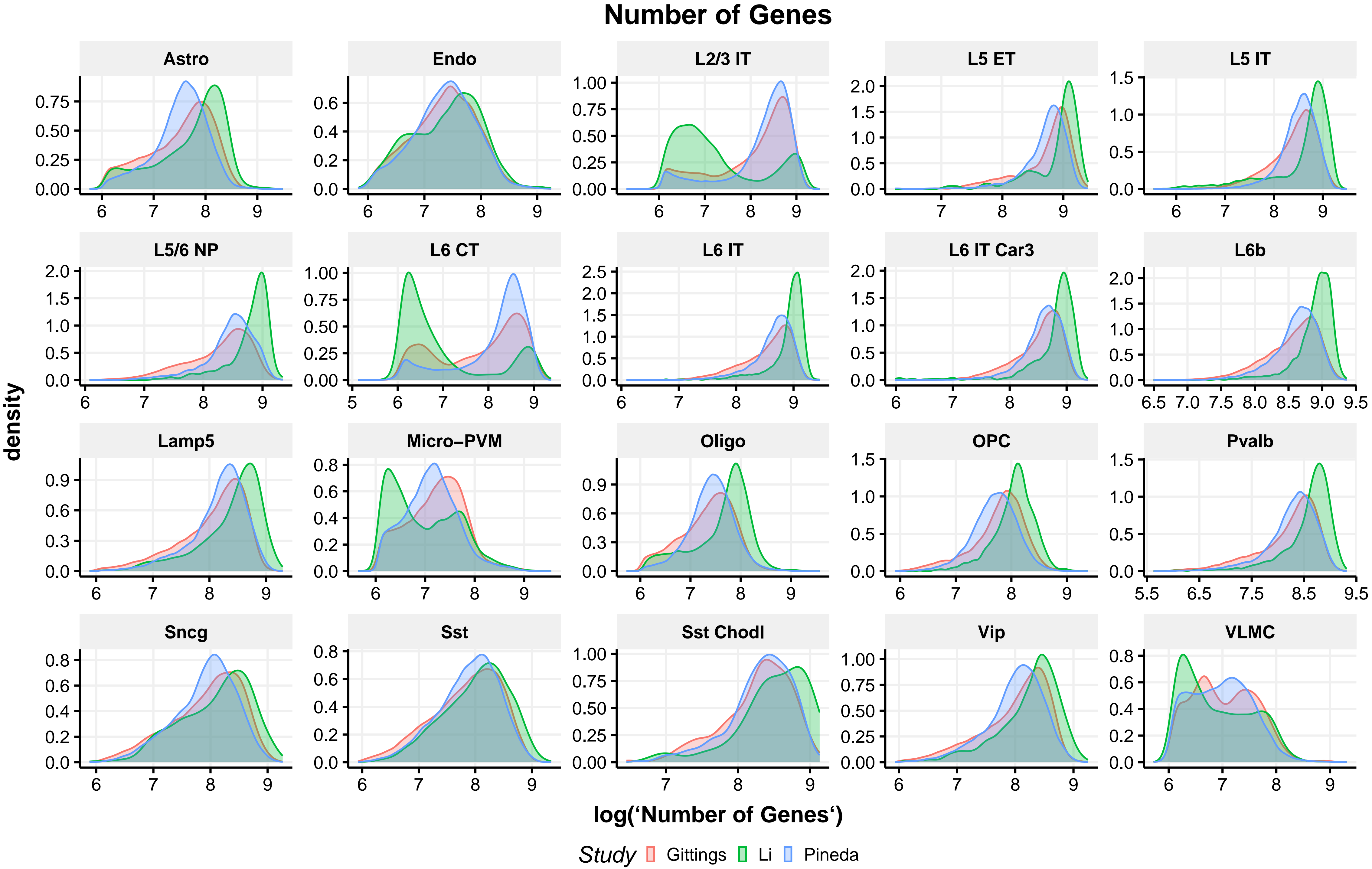

Number of Genes
density
Astro
0.00 0.25 0.50 0.75
6 7 8 9
Endo
0.0 0.2 0.4 0.6
6 7 8 9
L2/3 IT
0.00 0.25 0.50 0.75 1.00
6 7 8 9
L5 ET
0.0 0.5 1.0 1.5 2.0
7 8 9
L5 IT
0.0 0.5 1.0 1.5
6 7 8 9
L5/6 NP
0.0 0.5 1.0 1.5 2.0
6 7 8 9
L6 CT
0.00 0.25 0.50 0.75 1.00
5 6 7 8 9
L6 IT
0.0 0.5 1.0 1.5 2.0 2.5
6 7 8 9
L6 IT Car3
0.0 0.5 1.0 1.5 2.0
6 7 8 9
L6b
0.0 0.5 1.0 1.5 2.0
6.5 7.0 7.5 8.0 8.5 9.0 9.5
Lamp5
0.0 0.3 0.6 0.9
6 7 8 9
Micro–PVM
0.0 0.2 0.4 0.6 0.8
6 7 8 9
Oligo
0.0 0.3 0.6 0.9
6 7 8 9
OPC
0.0 0.5 1.0 1.5
6 7 8 9
Pvalb
0.0 0.5 1.0 1.5
5.5 6.5 7.5 8.5 9.5
Sncg
0.0 0.2 0.4 0.6 0.8
6 7 8 9
Sst
0.0 0.2 0.4 0.6 0.8
6 7 8 9
Sst Chodl
0.00 0.25 0.50 0.75 1.00
7 8 9
Vip
0.00 0.25 0.50 0.75 1.00
6 7 8 9
VLMC
0.0 0.2 0.4 0.6 0.8
6 7 8 9
log(‘Number of Genes‘)
Study
Gittings
Li
Pineda

### Supplementary Figure 4

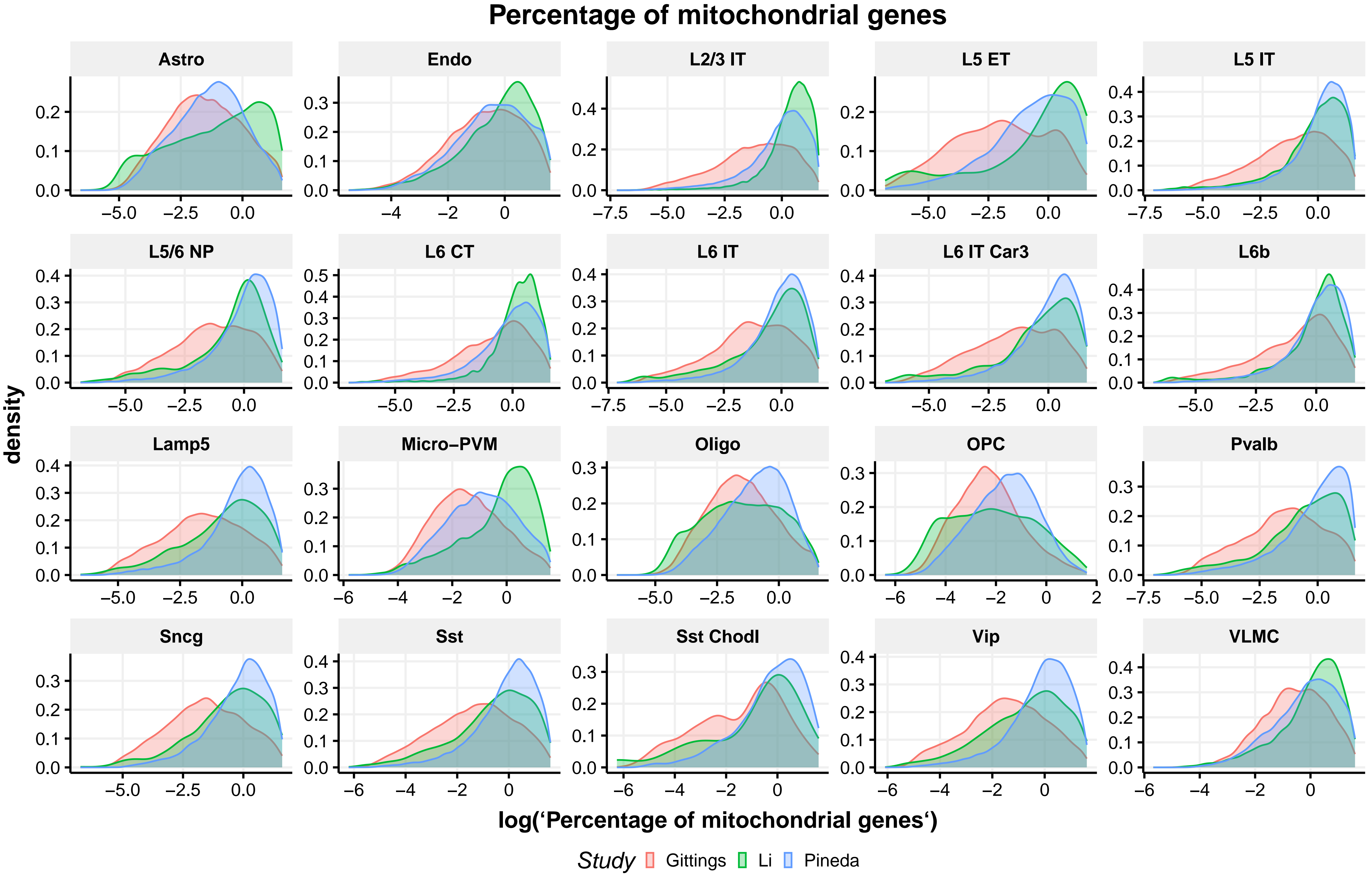

Percentage of mitochondrial genes
density
Astro
0.0 0.1 0.2
−5.0 −2.5 0.0
Endo
0.0 0.1 0.2 0.3
−4 −2 0
L2/3 IT
0.0 0.2 0.4
−7.5 −5.0 −2.5 0.0
L5 ET
0.0 0.1 0.2
−5.0 −2.5 0.0
L5 IT
0.0 0.1 0.2 0.3 0.4
−7.5 −5.0 −2.5 0.0
L5/6 NP
0.0 0.1 0.2 0.3 0.4
−5.0 −2.5 0.0
L6 CT
0.0 0.1 0.2 0.3 0.4 0.5
−5.0 −2.5 0.0
L6 IT
0.0 0.1 0.2 0.3 0.4
−7.5 −5.0 −2.5 0.0
L6 IT Car3
0.0 0.1 0.2 0.3 0.4
−5.0 −2.5 0.0
L6b
0.0 0.1 0.2 0.3 0.4
−5.0 −2.5 0.0
Lamp5
0.0 0.1 0.2 0.3 0.4
−5.0 −2.5 0.0
Micro−PVM
0.0 0.1 0.2 0.3
−6 −4 −2 0
Oligo
0.0 0.1 0.2 0.3
−5.0 −2.5 0.0
OPC
0.0 0.1 0.2 0.3
−6 −4 −2 0 2
Pvalb
0.0 0.1 0.2 0.3
−7.5 −5.0 −2.5 0.0
Sncg
0.0 0.1 0.2 0.3
−5.0 −2.5 0.0
Sst
0.0 0.1 0.2 0.3 0.4
−6 −4 −2 0
Sst Chodl
0.0 0.1 0.2 0.3
−6 −4 −2 0
Vip
0.0 0.1 0.2 0.3 0.4
−6 −4 −2 0
VLMC
0.0 0.1 0.2 0.3 0.4
−6 −4 −2 0
log(‘Percentage of mitochondrial genes‘)
Study
Gittings
Li
Pineda

### Supplementary Figure 5

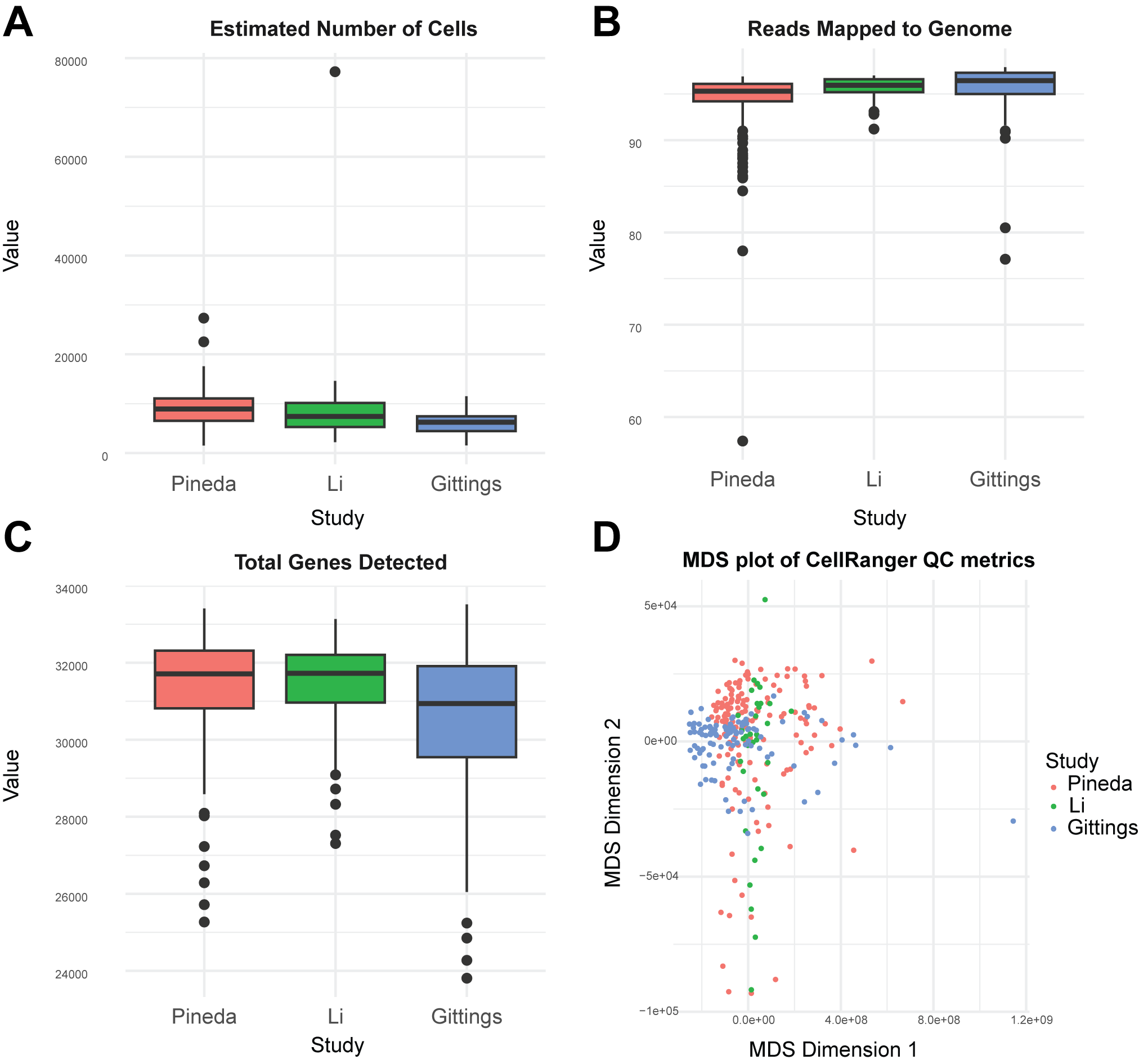

### Supplementary Figure 6

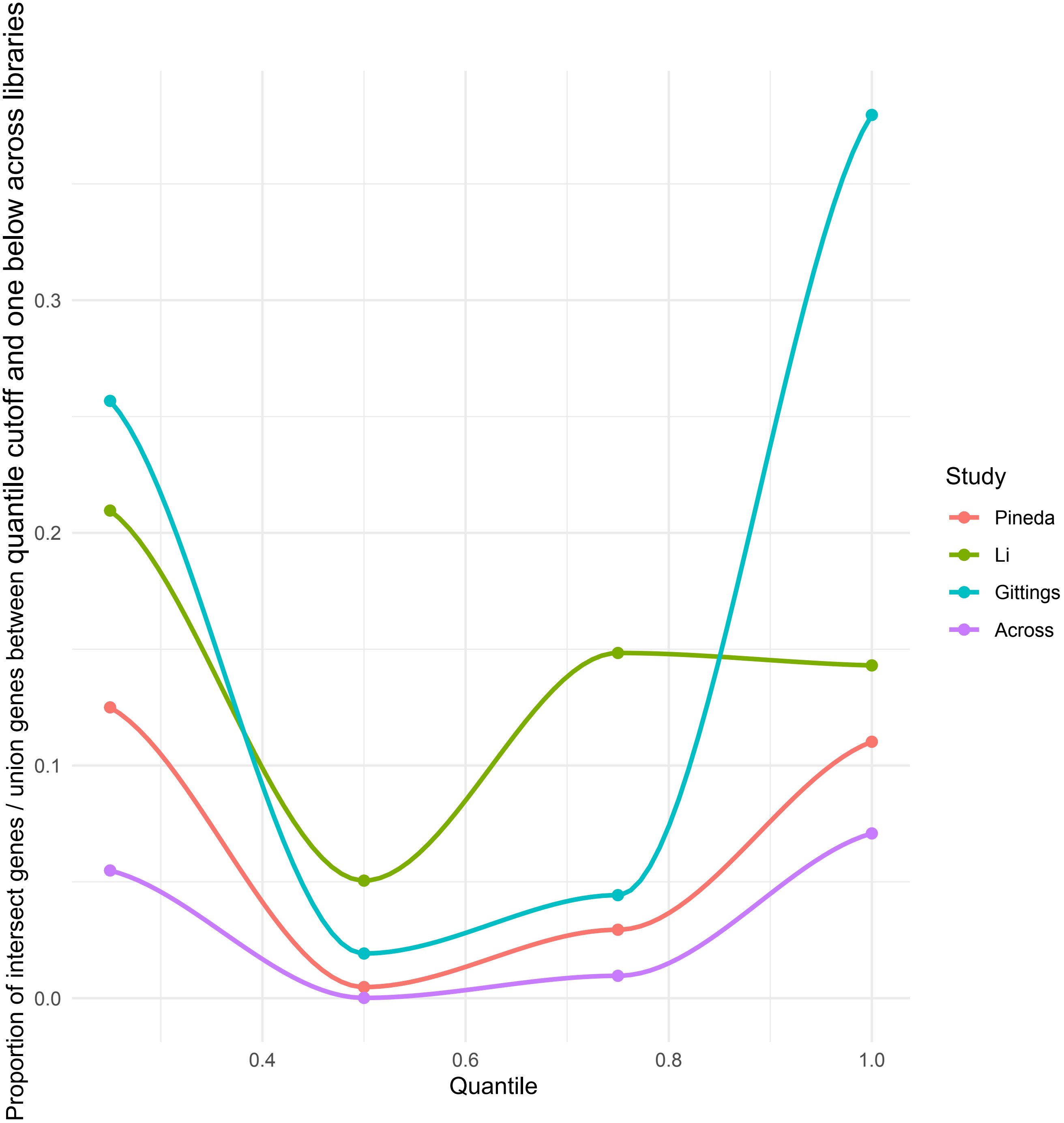

Proportion of intersect genes / union genes between quantile cutoff and one below across libraries
0.3
0.2
0.1
0.0
0.4
0.6
0.8
1.0
Quantile
Study
Pineda
Li
Gittings
Across

### Supplementary Figure 7

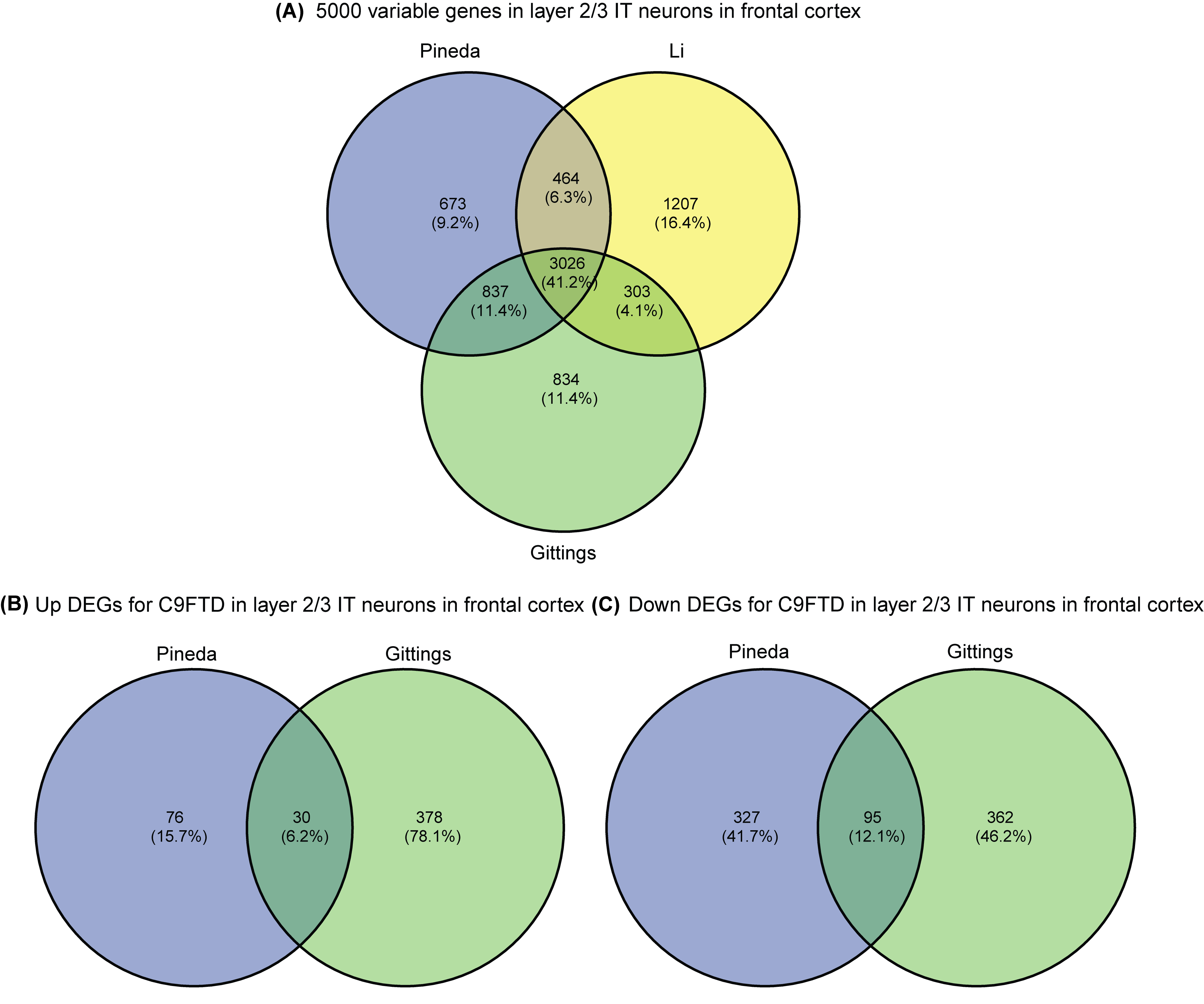

### Supplementary Figure 8

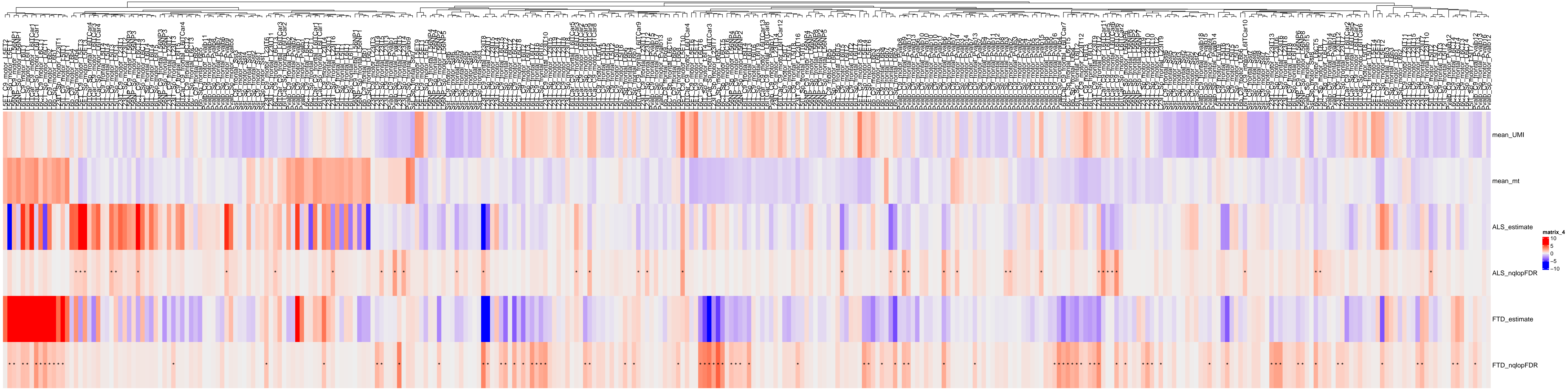

L5ET_C9_motor_L5ET2
L5ET_Sp_motor_L5ET1
L56NP_C9_motor_L56NP1
L56NP_Sp_motor_L56NP1
L6IT_C9_motor_L6IT1
L6IT_Sp_motor_L6IT1
L6ITCar_C9_motor_L6ITCar1
L6ITCar_Sp_motor_L6ITCar1
L6CT_C9_motor_L6CT1
L6CT_Sp_motor_L6CT1
L6b_C9_motor_L6b2
L6b_Sp_motor_L6b1
L23IT_Sp_motor_L23IT1
L5IT_C9_motor_L5IT1
L5IT_Sp_motor_L5IT1
L6b_C9_motor_L6b4
L6b_Sp_motor_L6b4
L5ET_C9_motor_L5ET3
L5ET_Sp_motor_L5ET3
L6ITCar_Sp_frontal_L6ITCar4
L6ITCar_C9_motor_L6ITCar3
L6ITCar_Sp_motor_L6ITCar4
L5IT_C9_frontal_L5IT4
L5IT_Sp_frontal_L5IT4
L5IT_C9_motor_L5IT3
L5IT_Sp_motor_L5IT3
L23IT_C9_motor_L23IT1
L23IT_Sp_motor_L23IT2
L56NP_C9_motor_L56NP3
L56NP_Sp_motor_L56NP3
L6CT_C9_motor_L6CT4
L6CT_Sp_motor_L6CT3
L6IT_Sp_frontal_L6IT4
L6IT_C9_motor_L6IT4
L6IT_Sp_motor_L6IT5
L56NP_C9_frontal_L56NP3
L56NP_Sp_frontal_L56NP3
L23IT_C9_frontal_L23IT2
L23IT_Sp_frontal_L23IT3
L6IT_C9_frontal_L6IT5
L6ITCar_C9_frontal_L6ITCar4
L6CT_C9_frontal_L6CT2
L6CT_Sp_frontal_L6CT3
L6b_C9_frontal_L6b5
L6b_Sp_frontal_L6b5
Pvalb_C9_motor_Pvalb11
Pvalb_C9_motor_Pvalb4
Pvalb_Sp_motor_Pvalb8
Pvalb_C9_frontal_Pvalb7
Pvalb_Sp_frontal_Pvalb6
Pvalb_C9_motor_Pvalb9
Pvalb_Sp_motor_Pvalb5
Sst_C9_frontal_Sst3
Sst_C9_motor_Sst4
Sst_Sp_motor_Sst4
Sst_C9_frontal_Sst1
Sst_Sp_frontal_Sst2
Sst_C9_motor_Sst1
Sst_Sp_motor_Sst1
L23IT_C9_motor_L23IT6
L23IT_Sp_frontal_L23IT11
L6CT_C9_frontal_L6CT3
L6ITCar_C9_frontal_L6ITCar3
L6ITCar_Sp_frontal_L6ITCar2
Pvalb_C9_frontal_Pvalb2
Pvalb_Sp_frontal_Pvalb2
Pvalb_C9_motor_Pvalb1
Pvalb_Sp_motor_Pvalb1
L6CT_C9_frontal_L6CT1
L6CT_Sp_frontal_L6CT1
L6ITCar_C9_frontal_L6ITCar1
L6ITCar_Sp_frontal_L6ITCar1
L23IT_C9_motor_L23IT4
L23IT_C9_frontal_L23IT1
L23IT_Sp_frontal_L23IT6
L5IT_C9_frontal_L5IT1
L5IT_Sp_frontal_L5IT1
L6IT_C9_frontal_L6IT1
L6IT_Sp_frontal_L6IT1
L56NP_C9_frontal_L56NP1
L56NP_Sp_frontal_L56NP1
L6b_C9_frontal_L6b1
L6b_Sp_frontal_L6b1
L23IT_C9_motor_L23IT3
L23IT_C9_frontal_L23IT4
L23IT_Sp_frontal_L23IT5
L23IT_C9_frontal_L23IT3
Pvalb_C9_frontal_Pvalb1
Pvalb_Sp_frontal_Pvalb1
L23IT_C9_frontal_L23IT5
L23IT_Sp_frontal_L23IT4
Pvalb_Sp_frontal_Pvalb9
Sst_Sp_frontal_Sst7
L5ET_C9_motor_L5ET9
L5ET_C9_motor_L5ET1
L5ET_Sp_motor_L5ET5
L56NP_C9_frontal_L56NP4
L56NP_Sp_frontal_L56NP4
L56NP_C9_motor_L56NP2
L56NP_Sp_motor_L56NP5
Sst_C9_motor_Sst6
Sst_Sp_motor_Sst6
Sst_C9_frontal_Sst5
Sst_Sp_frontal_Sst4
Sst_C9_motor_Sst5
Sst_Sp_motor_Sst5
Sst_C9_frontal_Sst4
Sst_Sp_frontal_Sst3
L23IT_C9_frontal_L23IT8
L23IT_Sp_frontal_L23IT1
L23IT_C9_motor_L23IT5
L23IT_Sp_motor_L23IT4
L6CT_C9_frontal_L6CT5
L6CT_Sp_frontal_L6CT2
L6CT_Sp_motor_L6CT2
L6CT_C9_motor_L6CT2
L6CT_Sp_motor_L6CT8
L6IT_C9_motor_L6IT2
L6IT_Sp_motor_L6IT3
L6IT_C9_frontal_L6IT7
L6IT_C9_frontal_L6IT6
L6IT_Sp_frontal_L6IT6
L23IT_C9_frontal_L23IT10
L23IT_Sp_motor_L23IT5
L23IT_C9_motor_L23IT9
L23IT_C9_motor_L23IT7
L23IT_C9_motor_L23IT8
L23IT_Sp_motor_L23IT8
L6ITCar_C9_frontal_L6ITCar5
L6ITCar_Sp_frontal_L6ITCar3
L6ITCar_C9_motor_L6ITCar2
L6ITCar_Sp_motor_L6ITCar5
L6ITCar_C9_motor_L6ITCar9
L6ITCar_C9_motor_L6ITCar8
L5IT_C9_motor_L5IT4
L5IT_C9_frontal_L5IT5
L5IT_Sp_frontal_L5IT5
L5IT_C9_frontal_L5IT2
L5IT_C9_motor_L5IT6
L5IT_Sp_motor_L5IT6
L6b_Sp_frontal_L6b6
L6b_C9_frontal_L6b4
L6b_Sp_frontal_L6b7
L6ITCar_C9_frontal_L6ITCar9
L23IT_C9_frontal_L23IT11
L23IT_Sp_frontal_L23IT12
Pvalb_C9_frontal_Pvalb15
Pvalb_Sp_frontal_Pvalb17
Pvalb_Sp_motor_Pvalb13
L6b_C9_frontal_L6b9
L6CT_Sp_frontal_L6CT6
L6b_C9_frontal_L6b6
L6b_Sp_frontal_L6b8
L5ET_C9_motor_L5ET10
L6ITCar_C9_motor_L6ITCar4
L5ET_C9_motor_L5ET6
L5ET_C9_motor_L5ET7
L6CT_Sp_motor_L6CT6
L6IT_Sp_motor_L6IT4
L6ITCar_Sp_motor_L6ITCar3
L23IT_Sp_motor_L23IT7
L6b_Sp_motor_L6b5
L6CT_Sp_motor_L6CT5
L6CT_C9_motor_L6CT6
L56NP_Sp_motor_L56NP4
L56NP_C9_motor_L56NP5
L56NP_Sp_motor_L56NP2
L6IT_C9_frontal_L6IT4
L6IT_Sp_frontal_L6IT3
L6IT_C9_motor_L6IT6
L6IT_Sp_frontal_L6IT9
L6ITCar_C9_motor_L6ITCar13
L6ITCar_C9_frontal_L6ITCar8
Pvalb_C9_motor_Pvalb17
L23IT_C9_motor_L23IT14
L6ITCar_C9_motor_L6ITCar12
L5IT_C9_motor_L5IT7
L5IT_Sp_motor_L5IT4
L5IT_C9_frontal_L5IT8
L23IT_C9_motor_L23IT16
L5IT_Sp_frontal_L5IT6
L56NP_C9_motor_L56NP4
L56NP_Sp_motor_L56NP7
L56NP_Sp_frontal_L56NP8
L56NP_C9_frontal_L56NP2
L56NP_Sp_frontal_L56NP5
L6b_C9_motor_L6b5
L6b_Sp_motor_L6b6
L6IT_Sp_frontal_L6IT5
L6IT_C9_motor_L6IT5
L6IT_Sp_motor_L6IT2
L6IT_C9_frontal_L6IT2
L6IT_Sp_frontal_L6IT7
L5ET_C9_motor_L5ET8
L5ET_Sp_motor_L5ET4
L5ET_Sp_motor_L5ET6
L6b_C9_motor_L6b3
L6b_Sp_motor_L6b3
L6b_C9_frontal_L6b8
L6b_C9_frontal_L6b7
L6b_C9_frontal_L6b2
L6b_Sp_frontal_L6b2
Pvalb_C9_motor_Pvalb8
Pvalb_C9_frontal_Pvalb9
Pvalb_Sp_frontal_Pvalb11
Pvalb_C9_motor_Pvalb13
Pvalb_Sp_motor_Pvalb6
Pvalb_C9_frontal_Pvalb10
Pvalb_Sp_frontal_Pvalb10
Pvalb_Sp_motor_Pvalb10
Pvalb_C9_motor_Pvalb10
Pvalb_Sp_motor_Pvalb11
Pvalb_C9_frontal_Pvalb6
Pvalb_Sp_frontal_Pvalb5
Pvalb_C9_frontal_Pvalb17
Pvalb_C9_motor_Pvalb14
Pvalb_Sp_motor_Pvalb3
Pvalb_Sp_motor_Pvalb14
Pvalb_C9_motor_Pvalb7
Pvalb_C9_frontal_Pvalb13
Pvalb_Sp_motor_Pvalb2
Pvalb_C9_frontal_Pvalb4
Pvalb_Sp_frontal_Pvalb7
Pvalb_C9_frontal_Pvalb11
Pvalb_Sp_frontal_Pvalb12
Pvalb_Sp_frontal_Pvalb8
Pvalb_Sp_frontal_Pvalb3
Pvalb_C9_motor_Pvalb2
Pvalb_C9_frontal_Pvalb3
Pvalb_C9_motor_Pvalb6
Pvalb_Sp_motor_Pvalb4
Pvalb_Sp_motor_Pvalb7
Pvalb_C9_motor_Pvalb5
Pvalb_C9_motor_Pvalb3
Pvalb_C9_motor_Pvalb15
Pvalb_C9_frontal_Pvalb8
Pvalb_C9_frontal_Pvalb5
Pvalb_C9_frontal_Pvalb16
Pvalb_Sp_frontal_Pvalb4
L6ITCar_C9_frontal_L6ITCar7
L6CT_Sp_frontal_L6CT5
L6b_Sp_frontal_L6b4
L6IT_Sp_frontal_L6IT2
L23IT_C9_motor_L23IT12
L6IT_C9_motor_L6IT3
L6IT_C9_frontal_L6IT3
L23IT_C9_frontal_L23IT9
L23IT_Sp_frontal_L23IT2
L6ITCar_C9_motor_L6ITCar11
L6ITCar_C9_motor_L6ITCar5
L6ITCar_C9_frontal_L6ITCar6
L6ITCar_C9_motor_L6ITCar6
L6ITCar_Sp_motor_L6ITCar2
L56NP_Sp_motor_L56NP6
L56NP_Sp_frontal_L56NP6
L56NP_Sp_frontal_L56NP2
L56NP_Sp_frontal_L56NP7
L23IT_Sp_motor_L23IT9
L23IT_C9_motor_L23IT10
L23IT_Sp_motor_L23IT10
L23IT_C9_motor_L23IT2
L23IT_Sp_frontal_L23IT9
Sst_C9_frontal_Sst6
Sst_Sp_frontal_Sst5
Sst_C9_motor_Sst3
Sst_Sp_motor_Sst3
Sst_C9_frontal_Sst2
Sst_Sp_frontal_Sst1
Sst_C9_motor_Sst2
Sst_Sp_motor_Sst2
Pvalb_C9_frontal_Pvalb18
Pvalb_Sp_frontal_Pvalb15
Pvalb_Sp_motor_Pvalb9
Pvalb_Sp_frontal_Pvalb14
L5IT_C9_motor_L5IT9
L5IT_C9_frontal_L5IT6
L5IT_Sp_frontal_L5IT3
L5IT_C9_motor_L5IT5
L5IT_Sp_motor_L5IT5
L6b_C9_motor_L6b6
L6ITCar_C9_motor_L6ITCar10
Sst_C9_frontal_Sst7
Sst_Sp_frontal_Sst6
Sst_Sp_frontal_Sst8
Sst_C9_motor_Sst7
Sst_Sp_motor_Sst7
L23IT_C9_motor_L23IT13
L23IT_Sp_motor_L23IT6
L23IT_C9_frontal_L23IT6
L23IT_Sp_frontal_L23IT8
L6IT_C9_frontal_L6IT8
L6IT_Sp_frontal_L6IT8
L56NP_C9_motor_L56NP6
L56NP_Sp_motor_L56NP8
Pvalb_Sp_motor_Pvalb15
Sst_Sp_motor_Sst8
L6CT_C9_motor_L6CT5
L5IT_Sp_motor_L5IT8
L6CT_Sp_motor_L6CT7
Pvalb_C9_frontal_Pvalb14
Pvalb_Sp_frontal_Pvalb16
L23IT_C9_frontal_L23IT12
L23IT_Sp_frontal_L23IT7
L6ITCar_C9_frontal_L6ITCar2
L6ITCar_Sp_frontal_L6ITCar5
L6ITCar_C9_motor_L6ITCar7
L6ITCar_Sp_motor_L6ITCar6
L5IT_C9_motor_L5IT8
L5IT_C9_frontal_L5IT7
L5ET_C9_motor_L5ET4
L5ET_C9_motor_L5ET3
L5ET_Sp_motor_L5ET2
L6b_C9_frontal_L6b3
L6b_Sp_frontal_L6b3
L6b_C9_motor_L6b1
L6b_Sp_motor_L6b2
L23IT_C9_motor_L23IT11
L23IT_Sp_motor_L23IT11
L23IT_C9_motor_L23IT15
L23IT_Sp_motor_L23IT3
L23IT_C9_frontal_L23IT7
L23IT_Sp_frontal_L23IT10
L5IT_C9_motor_L5IT2
L5IT_Sp_motor_L5IT2
L5IT_C9_frontal_L5IT3
L5IT_Sp_frontal_L5IT2
Pvalb_C9_motor_Pvalb12
L6CT_C9_frontal_L6CT4
L6CT_Sp_frontal_L6CT4
L6CT_C9_motor_L6CT3
L6CT_Sp_motor_L6CT4
L5IT_Sp_motor_L5IT7
Pvalb_C9_frontal_Pvalb12
Pvalb_Sp_frontal_Pvalb13
Pvalb_C9_motor_Pvalb16
Pvalb_Sp_motor_Pvalb12
mean_UMI
mean_mt
ALS_estimate
ALS_nqlopFDR
FTD_estimate
FTD_nqlopFDR
matrix_4
10
5
0
−5
−10

### Supplementary Figure 9

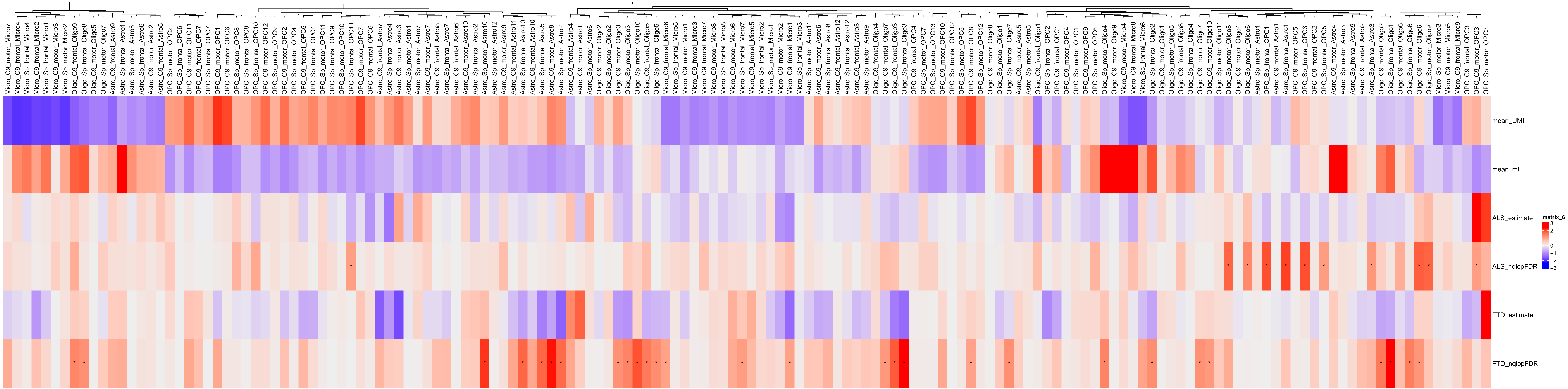

Micro_C9_motor_Micro7
Micro_C9_frontal_Micro4
Micro_Sp_frontal_Micro4
Micro_C9_frontal_Micro2
Micro_Sp_frontal_Micro1
Micro_C9_motor_Micro3
Micro_Sp_motor_Micro2
Oligo_C9_frontal_Oligo9
Oligo_Sp_frontal_Oligo8
Oligo_C9_motor_Oligo5
Oligo_Sp_motor_Oligo7
Astro_C9_frontal_Astro9
Astro_Sp_frontal_Astro11
Astro_Sp_motor_Astro8
Astro_Sp_frontal_Astro6
Astro_C9_motor_Astro2
Astro_C9_frontal_Astro5
OPC_Sp_motor_OPC2
OPC_Sp_frontal_OPC6
OPC_C9_motor_OPC11
OPC_C9_frontal_OPC7
OPC_Sp_frontal_OPC7
OPC_C9_motor_OPC1
OPC_C9_motor_OPC6
OPC_Sp_motor_OPC8
OPC_Sp_frontal_OPC8
OPC_Sp_frontal_OPC10
OPC_C9_motor_OPC12
OPC_Sp_motor_OPC9
OPC_C9_motor_OPC2
OPC_Sp_motor_OPC4
OPC_C9_frontal_OPC5
OPC_Sp_frontal_OPC4
OPC_Sp_motor_OPC11
OPC_Sp_frontal_OPC9
OPC_Sp_motor_OPC10
OPC_Sp_frontal_OPC11
OPC_C9_motor_OPC7
OPC_C9_frontal_OPC6
Astro_C9_frontal_Astro7
Astro_Sp_frontal_Astro4
Astro_C9_motor_Astro3
Astro_Sp_motor_Astro1
Astro_Sp_motor_Astro7
Astro_C9_motor_Astro7
Astro_C9_frontal_Astro8
Astro_Sp_frontal_Astro7
Astro_C9_frontal_Astro6
Astro_C9_motor_Astro10
Astro_Sp_frontal_Astro2
Astro_Sp_motor_Astro10
Astro_Sp_motor_Astro12
Astro_C9_motor_Astro9
Astro_C9_frontal_Astro11
Astro_Sp_frontal_Astro10
Astro_C9_frontal_Astro10
Astro_Sp_frontal_Astro5
Astro_C9_motor_Astro8
Astro_Sp_motor_Astro2
Astro_C9_frontal_Astro4
Astro_C9_motor_Astro1
Astro_Sp_motor_Astro6
Oligo_C9_motor_Oligo2
Oligo_Sp_motor_Oligo2
Oligo_C9_motor_Oligo3
Oligo_Sp_motor_Oligo3
Oligo_Sp_motor_Oligo10
Oligo_C9_frontal_Oligo5
Oligo_Sp_frontal_Oligo5
Micro_C9_frontal_Micro6
Micro_Sp_frontal_Micro5
Micro_C9_motor_Micro1
Micro_C9_frontal_Micro3
Micro_C9_frontal_Micro7
Micro_C9_motor_Micro8
Micro_Sp_frontal_Micro8
Micro_C9_motor_Micro6
Micro_Sp_frontal_Micro7
Micro_C9_frontal_Micro5
Micro_Sp_frontal_Micro2
Micro_Sp_motor_Micro1
Micro_C9_motor_Micro2
Micro_C9_frontal_Micro1
Micro_Sp_frontal_Micro3
Astro_Sp_motor_Astro11
Astro_C9_motor_Astro6
Astro_Sp_frontal_Astro8
Astro_C9_frontal_Astro12
Astro_Sp_frontal_Astro12
Astro_C9_frontal_Astro3
Astro_Sp_motor_Astro9
Oligo_C9_frontal_Oligo4
Oligo_C9_frontal_Oligo7
Oligo_C9_frontal_Oligo3
Oligo_Sp_frontal_Oligo3
OPC_C9_frontal_OPC4
OPC_Sp_motor_OPC7
OPC_Sp_motor_OPC13
OPC_C9_motor_OPC10
OPC_Sp_frontal_OPC12
OPC_Sp_motor_OPC5
OPC_C9_motor_OPC8
OPC_Sp_motor_OPC12
Oligo_C9_motor_Oligo8
Oligo_Sp_motor_Oligo1
Oligo_Sp_frontal_Oligo7
Astro_C9_motor_Astro5
Astro_Sp_motor_Astro5
Oligo_C9_frontal_Oligo1
OPC_Sp_frontal_OPC2
OPC_C9_frontal_OPC1
OPC_C9_motor_OPC4
OPC_Sp_motor_OPC1
OPC_C9_motor_OPC9
OPC_Sp_motor_OPC6
Oligo_Sp_motor_Oligo4
Oligo_C9_motor_Oligo9
Micro_C9_motor_Micro4
Micro_C9_frontal_Micro8
Micro_Sp_frontal_Micro6
Oligo_Sp_frontal_Oligo2
Oligo_C9_motor_Oligo1
Oligo_Sp_motor_Oligo5
Oligo_C9_frontal_Oligo8
Oligo_Sp_frontal_Oligo4
Oligo_C9_motor_Oligo7
Oligo_C9_motor_Oligo10
Oligo_Sp_motor_Oligo11
Oligo_Sp_motor_Oligo8
Oligo_C9_motor_Oligo4
Oligo_Sp_motor_Oligo6
Astro_Sp_motor_Astro4
OPC_Sp_frontal_OPC1
Astro_C9_frontal_Astro1
Astro_Sp_frontal_Astro1
OPC_C9_motor_OPC5
OPC_Sp_frontal_OPC3
OPC_C9_frontal_OPC2
OPC_Sp_frontal_OPC5
Astro_C9_motor_Astro4
Astro_Sp_motor_Astro3
Astro_Sp_frontal_Astro9
Astro_C9_frontal_Astro2
Astro_Sp_frontal_Astro3
Oligo_C9_frontal_Oligo2
Oligo_Sp_frontal_Oligo1
Oligo_C9_frontal_Oligo6
Oligo_Sp_frontal_Oligo6
Oligo_C9_motor_Oligo6
Oligo_Sp_motor_Oligo9
Micro_Sp_motor_Micro3
Micro_C9_motor_Micro5
Micro_C9_frontal_Micro9
OPC_C9_frontal_OPC3
OPC_C9_motor_OPC3
OPC_Sp_motor_OPC3
mean_UMI
mean_mt
ALS_estimate
ALS_nqlopFDR
FTD_estimate
FTD_nqlopFDR
matrix_6
3
2
1
0
−1
−2
−3

### Supplementary Figure 10

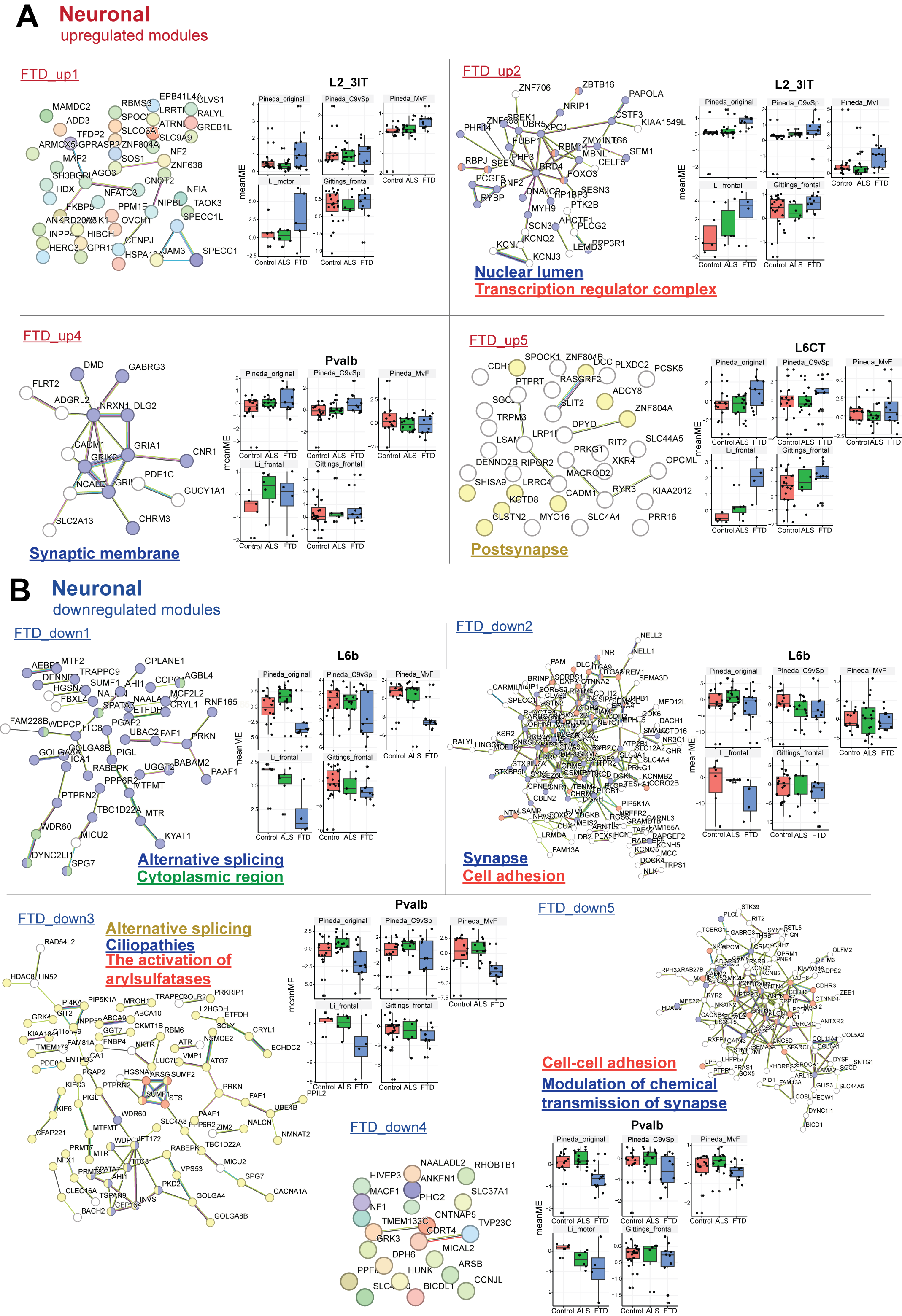

### Supplementary Figure 12

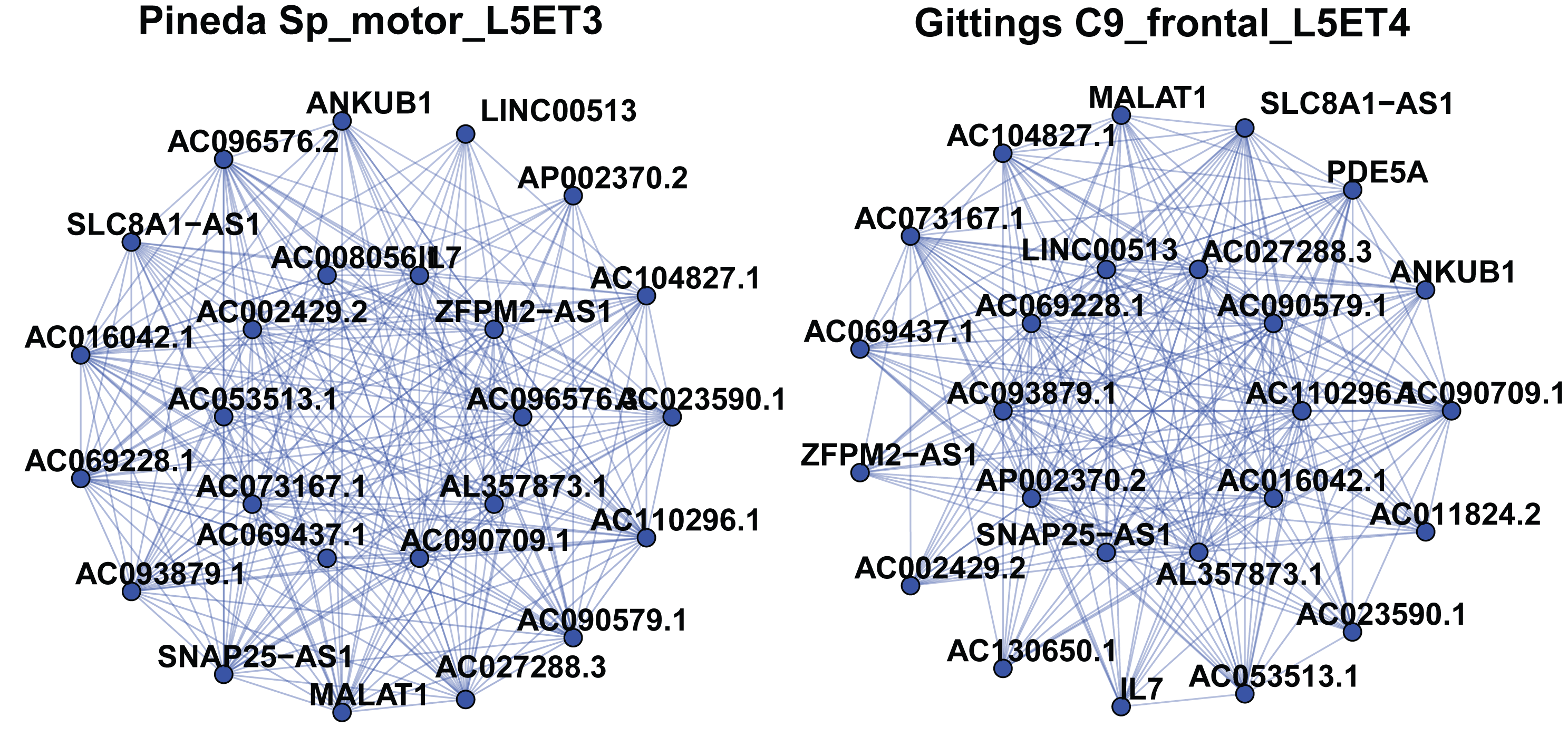

### Supplementary Figure 13

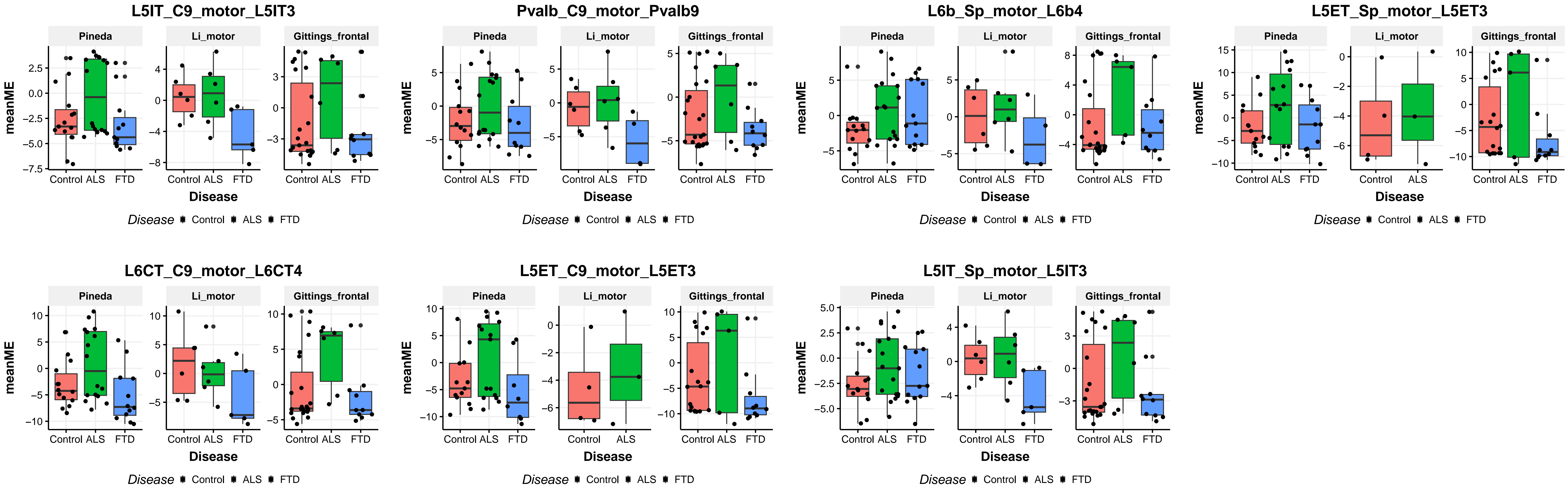

L5IT_C9_motor_L5IT3
meanME
Pineda
2.5
0.0
−2.5
−5.0
−7.5
Control
ALS
FTD
Li_motor
4
0
−4
−8
Control
ALS
FTD
Gittings_frontal
3
0
−3
Control
ALS
FTD
Disease
Disease Control ALS FTD

Pvalb_C9_motor_Pvalb9
meanME
Pineda
5
0
−5
Control
ALS
FTD
Li_motor
5
0
−5
Control
ALS
FTD
Gittings_frontal
5
0
−5
Control
ALS
FTD
Disease
Disease Control ALS FTD

L6b_Sp_motor_L6b4
meanME
Pineda
5
0
−5
Control
ALS
FTD
Li_motor
5
0
−5
Control
ALS
FTD
Gittings_frontal
8
4
0
−4
Control
ALS
FTD
Disease
Disease Control ALS FTD

L5ET_Sp_motor_L5ET3
meanME
Pineda
15
10
5
0
−5
−10
Control
ALS
FTD
Li_motor
0
−2
−4
−6
Control
ALS
Gittings_frontal
10
5
0
−5
−10
Control
ALS
FTD
Disease
Disease Control ALS FTD

L6CT_C9_motor_L6CT4
meanME
Pineda
10
5
0
−5
−10
Control
ALS
FTD
Li_motor
10
5
0
−5
Control
ALS
FTD
Gittings_frontal
10
5
0
−5
Control
ALS
FTD
Disease
Disease Control ALS FTD

L5ET_C9_motor_L5ET3
meanME
Pineda
10
5
0
−5
−10
Control
ALS
FTD
Li_motor
0
−2
−4
−6
Control
ALS
Gittings_frontal
10
5
0
−5
−10
Control
ALS
FTD
Disease
Disease Control ALS FTD

L5IT_Sp_motor_L5IT3
meanME
Pineda
5.0
2.5
0.0
−2.5
−5.0
Control
ALS
FTD
Li_motor
4
0
−4
Control
ALS
FTD
Gittings_frontal
3
0
−3
Control
ALS
FTD
Disease
Disease Control ALS FTD

### Supplementary Figure 14

#### Oligo_Sp_frontal_Oligo6

(Half-lncRNA module)

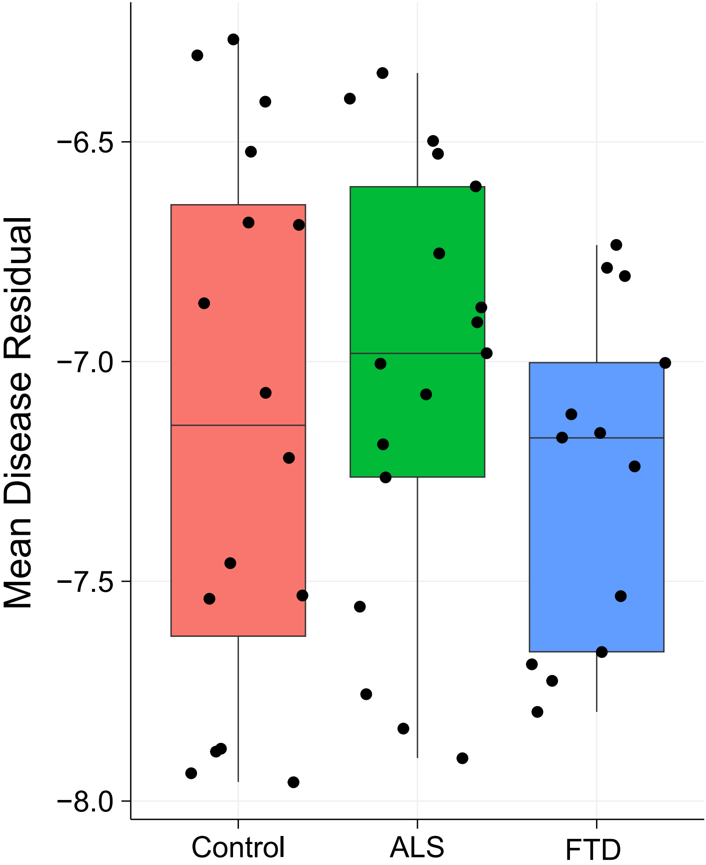

### Supplementary Figure 17

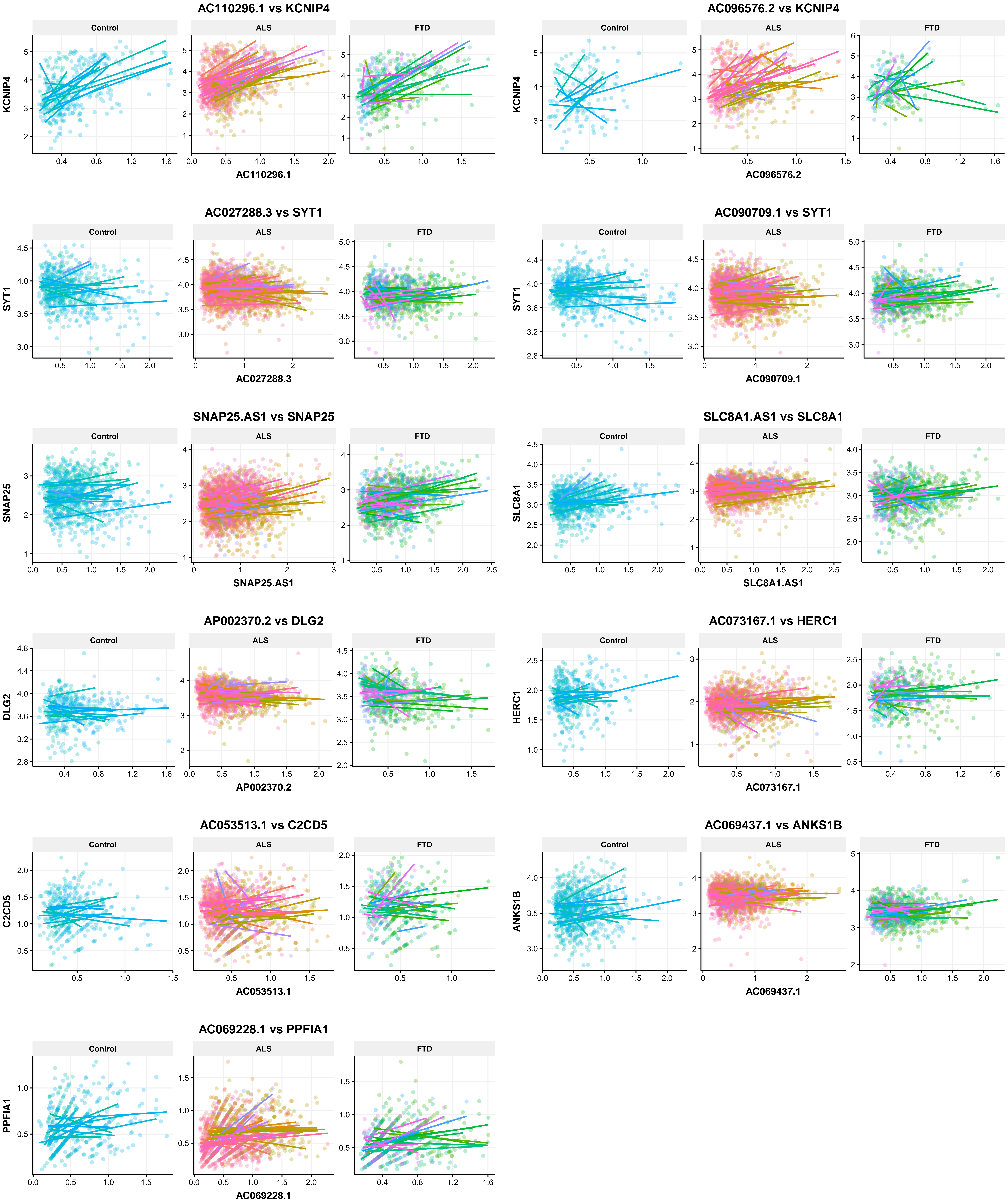

AC110296.1 vs KCNIP4
Control
ALS
FTD
KCNIP4
2 3 4 5
1 2 3 4 5
1 2 3 4 5
0.4 0.8 1.2 1.6
0.0 0.5 1.0 1.5 2.0
0.5 1.0 1.5
AC110296.1

AC096576.2 vs KCNIP4
Control
ALS
FTD
KCNIP4
3 4 5
1 2 3 4 5
1 2 3 4 5 6
0.5 1.0
0.5 1.0 1.5
0.4 0.8 1.2 1.6
AC096576.2

AC027288.3 vs SYT1
Control
ALS
FTD
SYT1
3.0 3.5 4.0 4.5
3.0 3.5 4.0 4.5
3.0 3.5 4.0 4.5 5.0
0.5 1.0 1.5 2.0
0 1 2
0.5 1.0 1.5 2.0
AC027288.3

AC090709.1 vs SYT1
Control
ALS
FTD
SYT1
2.8 3.2 3.6 4.0 4.4
3.0 3.5 4.0 4.5
3.0 3.5 4.0 4.5 5.0
0.5 1.0 1.5
0 1 2
0.5 1.0 1.5 2.0
AC090709.1

SNAP25.AS1 vs SNAP25
Control
ALS
FTD
SNAP25
1 2 3
1 2 3 4
1 2 3 4
0.0 0.5 1.0 1.5 2.0
0 1 2 3
0.5 1.0 1.5 2.0 2.5
SNAP25.AS1

SLC8A1.AS1 vs SLC8A1
Control
ALS
FTD
SLC8A1
2.0 2.5 3.0 3.5 4.0 4.5
1 2 3 4
2.0 2.5 3.0 3.5 4.0
0.5 1.0 1.5 2.0
0.0 0.5 1.0 1.5 2.0 2.5
0.5 1.0 1.5 2.0
SLC8A1.AS1

AP002370.2 vs DLG2
Control
ALS
FTD
DLG2
2.8 3.2 3.6 4.0 4.4 4.8
2 3 4
2.0 2.5 3.0 3.5 4.0 4.5
0.4 0.8 1.2 1.6
0.0 0.5 1.0 1.5 2.0
0.5 1.0 1.5
AP002370.2

AC073167.1 vs HERC1
Control
ALS
FTD
HERC1
1.0 1.5 2.0 2.5
1 2 3
0.5 1.0 1.5 2.0 2.5
0.5 1.0 1.5 2.0
0.5 1.0 1.5
0.4 0.8 1.2 1.6
AC073167.1

AC053513.1 vs C2CD5
Control
ALS
FTD
C2CD5
0.5 1.0 1.5 2.0
0.5 1.0 1.5 2.0
0.5 1.0 1.5 2.0
0.5 1.0 1.5
0.5 1.0 1.5
0.5 1.0
AC053513.1

AC069437.1 vs ANKS1B
Control
ALS
FTD
ANKS1B
3.0 3.5 4.0
2 3 4
2 3 4 5
0.0 0.5 1.0 1.5 2.0
0 1 2
0.5 1.0 1.5 2.0
AC069437.1

AC069228.1 vs PPFIA1
Control
ALS
FTD
PPFIA1
0.5 1.0
0.5 1.0 1.5
0.5 1.0 1.5
0.0 0.5 1.0 1.5
0.0 0.5 1.0 1.5 2.0
0.4 0.8 1.2 1.6
AC069228.1

### Supplementary Figure 18

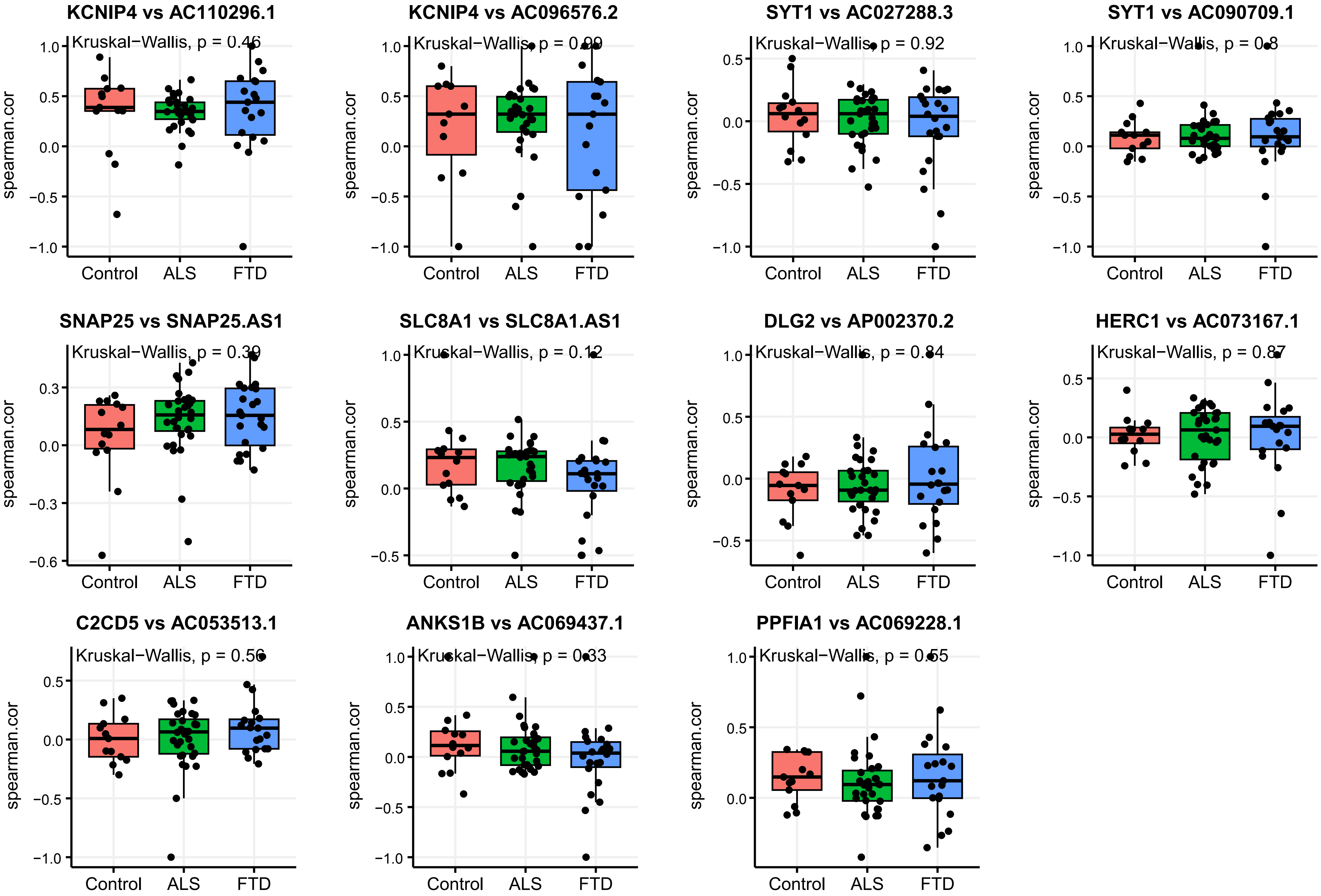

KCNIP4 vs AC110296.1
Kruskal−Wallis, p = 0.46
spearman.cor
1.0
0.5
0.0
−0.5
−1.0
Control
ALS
FTD
KCNIP4 vs AC096576.2
Kruskal−Wallis, p = 0.99
spearman.cor
1.0
0.5
0.0
−0.5
−1.0
Control
ALS
FTD
SYT1 vs AC027288.3
Kruskal−Wallis, p = 0.92
spearman.cor
0.5
0.0
−0.5
−1.0
Control
ALS
FTD
SYT1 vs AC090709.1
Kruskal−Wallis, p = 0.8
spearman.cor
1.0
0.5
0.0
−0.5
−1.0
Control
ALS
FTD
SNAP25 vs SNAP25.AS1
Kruskal−Wallis, p = 0.39
spearman.cor
0.3
0.0
−0.3
−0.6
Control
ALS
FTD
SLC8A1 vs SLC8A1.AS1
Kruskal−Wallis, p = 0.12
spearman.cor
1.0
0.5
0.0
−0.5
Control
ALS
FTD
DLG2 vs AP002370.2
Kruskal−Wallis, p = 0.84
spearman.cor
1.0
0.5
0.0
−0.5
Control
ALS
FTD
HERC1 vs AC073167.1
Kruskal−Wallis, p = 0.87
spearman.cor
0.5
0.0
−0.5
−1.0
Control
ALS
FTD
C2CD5 vs AC053513.1
Kruskal−Wallis, p = 0.56
spearman.cor
0.5
0.0
−0.5
−1.0
Control
ALS
FTD
ANKS1B vs AC069437.1
Kruskal−Wallis, p = 0.33
spearman.cor
1.0
0.5
0.0
−0.5
−1.0
Control
ALS
FTD
PPFIA1 vs AC069228.1
Kruskal−Wallis, p = 0.55
spearman.cor
1.0
0.5
0.0
Control
ALS
FTD

### Supplementary Figure 19

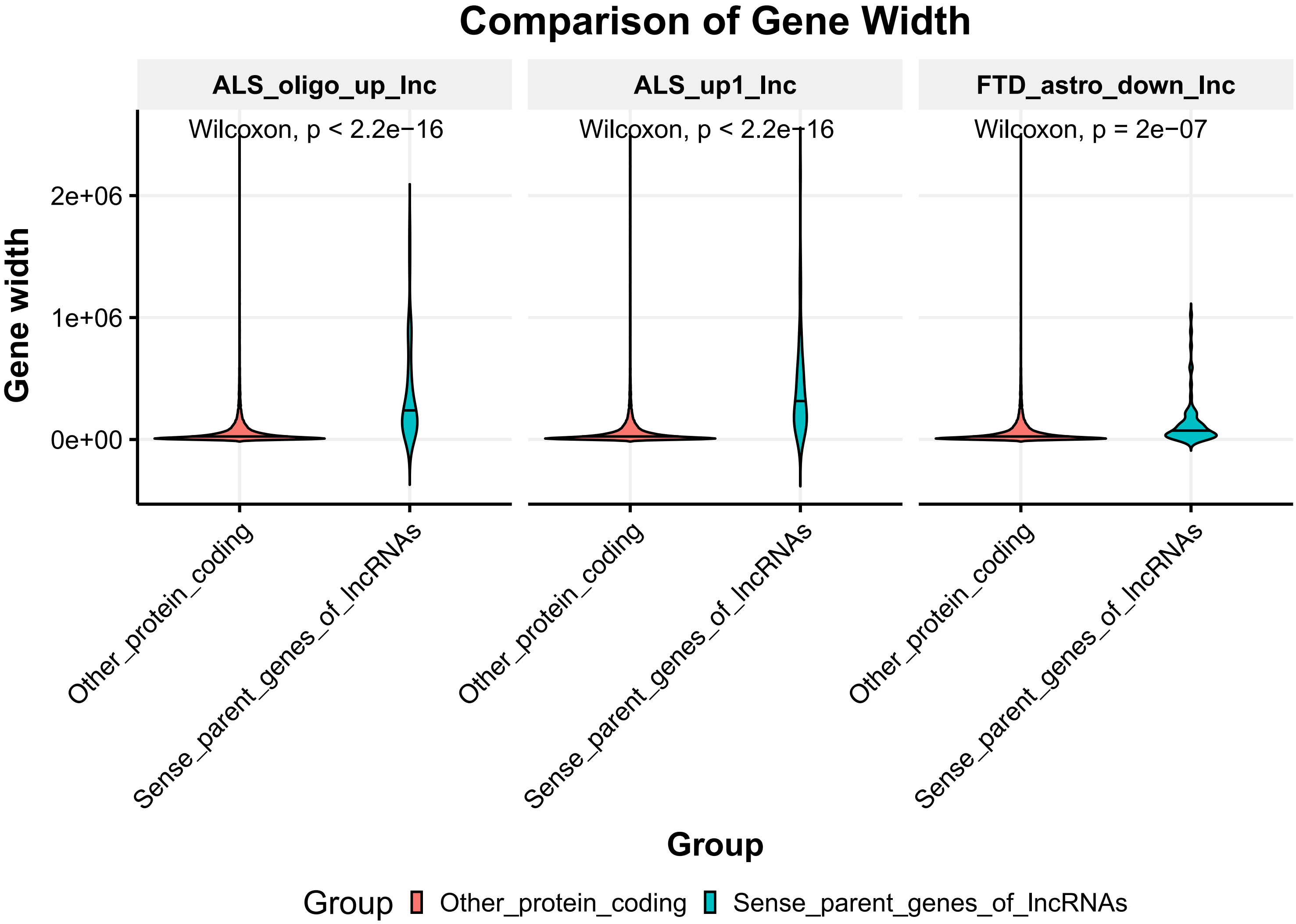

Comparison of Gene Width
ALS_oligo_up_lnc
ALS_up1_lnc
FTD_astro_down_lnc
Wilcoxon, p < 2.2e−16
Wilcoxon, p < 2.2e−16
Wilcoxon, p = 2e−07
Gene width
2e+06
1e+06
0e+00
Other_protein_coding
Sense_parent_genes_of_lncRNAs
Other_protein_coding
Sense_parent_genes_of_lncRNAs
Other_protein_coding
Sense_parent_genes_of_lncRNAs
Group
Group
Other_protein_coding
Sense_parent_genes_of_lncRNAs

### Supplementary Figure 20

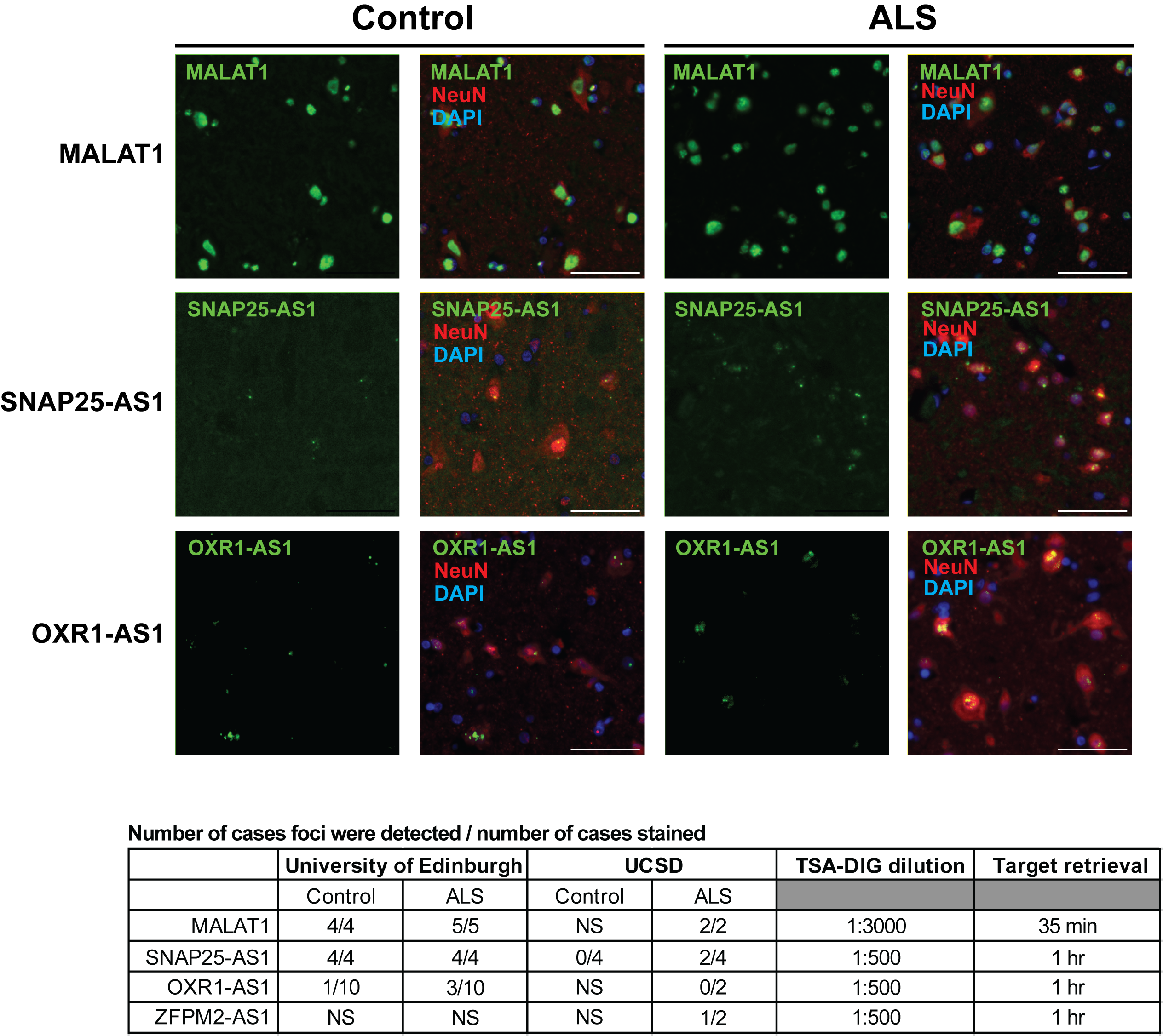

### Supplementary Figure 21

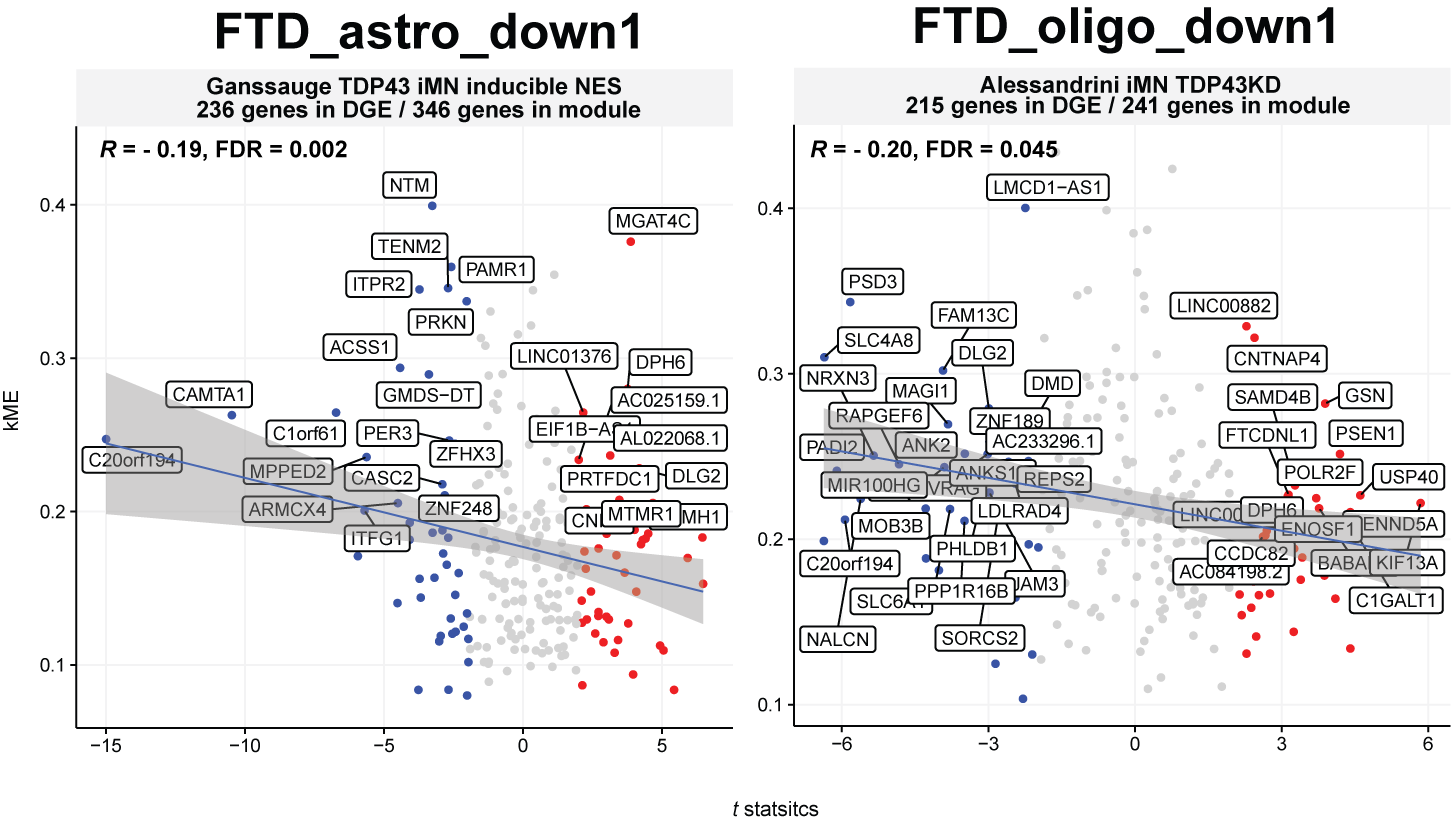
