## Supplementary Figure 15 for "Reproducible ALS- and FTD-Specific Transcriptomic Changes: A Brain snRNA-seq Meta-Analysis"

### Signature lncRNAs are internal antisense transcripts of long, highly expressed oligodendrocytic genes

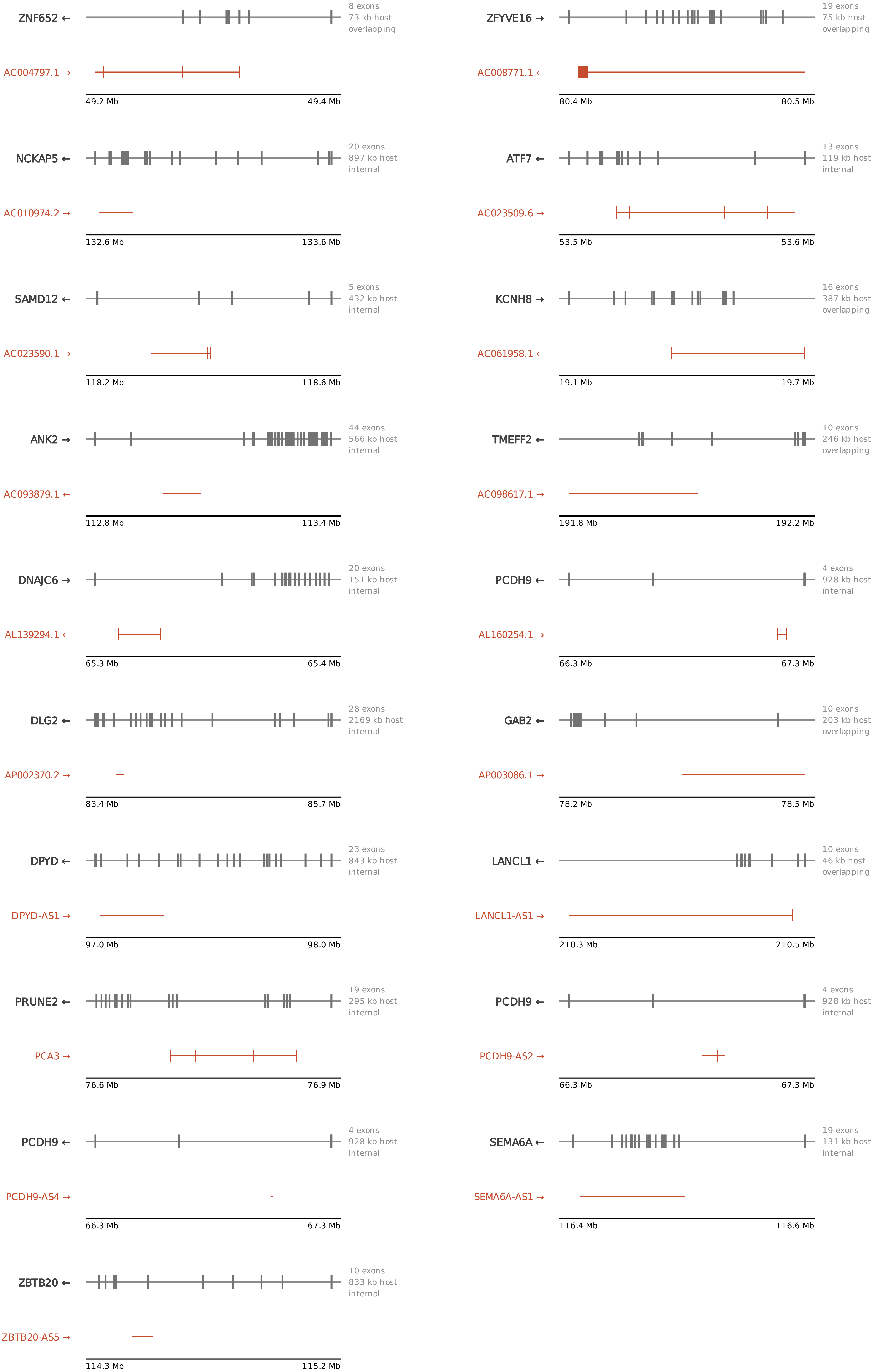
