## Supplementary Figure 16 for "Reproducible ALS- and FTD-Specific Transcriptomic Changes: A Brain snRNA-seq Meta-Analysis"

### Signature lncRNAs are internal antisense or intergenic transcripts of highly expressed astrocytic genes

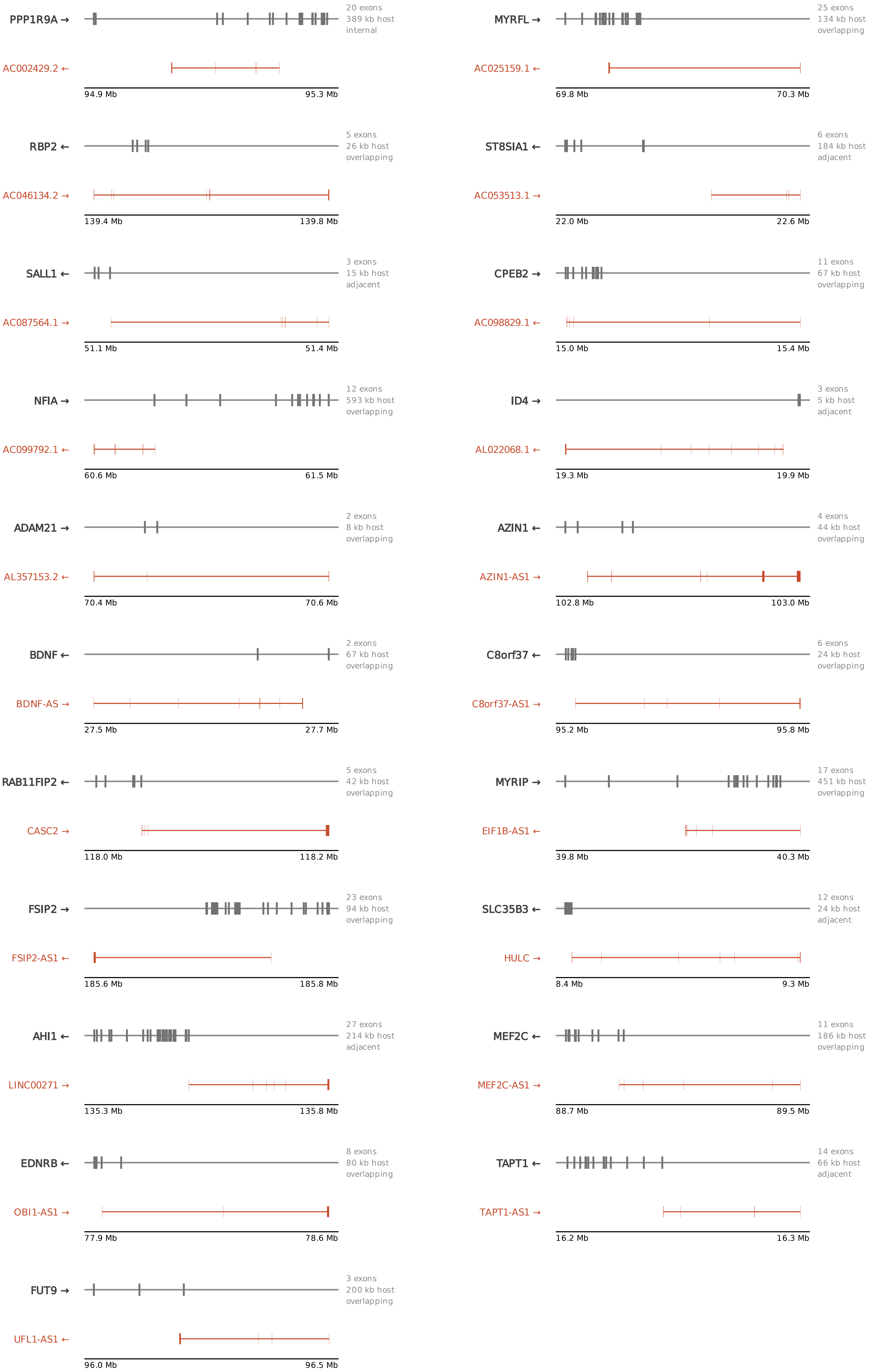
